# An anti-biofilm agonist activates the phosphodiesterase BifA by stabilising an asymmetric conformation

**DOI:** 10.64898/2026.12.25.776753

**Authors:** Raphael Dias Teixeira, Inga Scheidat, Andreas Kaczmarczyk, Sebastian Hiller, Urs Jenal

## Abstract

Pharmacological stimulation of bacterial biofilm dispersal represents a promising strategy to improve antibiotic efficacy against chronic infections. The small-molecule agonist H6-335-P1 promotes biofilm dispersal in *Pseudomonas aeruginosa* by activating the c-di-GMP phosphodiesterase BifA. Here, we show that a single agonist molecule binds to an amphipathic pocket at the EAL-domain dimer interface, engaging conserved structural elements that connect the interface to the catalytic centre. Crystal structures reveal that H6-335-P1 stabilises an asymmetric dimer conformation in which the highly conserved Glu551 of one protomer moves into the active site to coordinate an additional Mg^2+^ ion. A systematic survey of EAL-domain structures links the active-site positioning of this glutamic acid to enzyme activation. Our findings thus reveal a conserved conformational switch that couples dimer asymmetrisation to phosphodiesterase activation. This allosteric regulation mechanism and the observation that H6-335-P1 selectively stimulates phosphodiesterases from phylogenetically distinct bacteria provide a unique opportunity for developing small-molecule phosphodiesterase agonists as biofilm-dispersing agents.

## Introduction

Bacterial biofilms contribute significantly to chronic and device-associated infections^1,2^. Within these matrix-embedded communities, bacteria exhibit increased tolerance to antibiotics and resist immune clearance^3,4^, making biofilm-associated infections difficult to eradicate^5^. Compounds that promote biofilm dispersal are therefore promising adjuvants for enhancing the efficacy of existing antibiotics. A recent screen for molecules that reduce biofilm formation in *P. aeruginosa*, followed by chemical optimisation, yielded 4-[(2-fluorophenyl)hydrazinylidene]pyrazole-3,5-diamine^6,7^ (Fig. 1a). This diaminopyrazole, termed H6-335-P1, prevents biofilm formation, disperses established biofilms and, in combination with antibiotics, improves the eradication of implant- and catheter-associated infections in mice^6,8^. A structure–activity study showed that the diaminopyrazole ring is indispensable for activity and that the aryl ring tolerates only small substituents, suggesting a tightly constrained binding site^7^.

**Figure 1.**
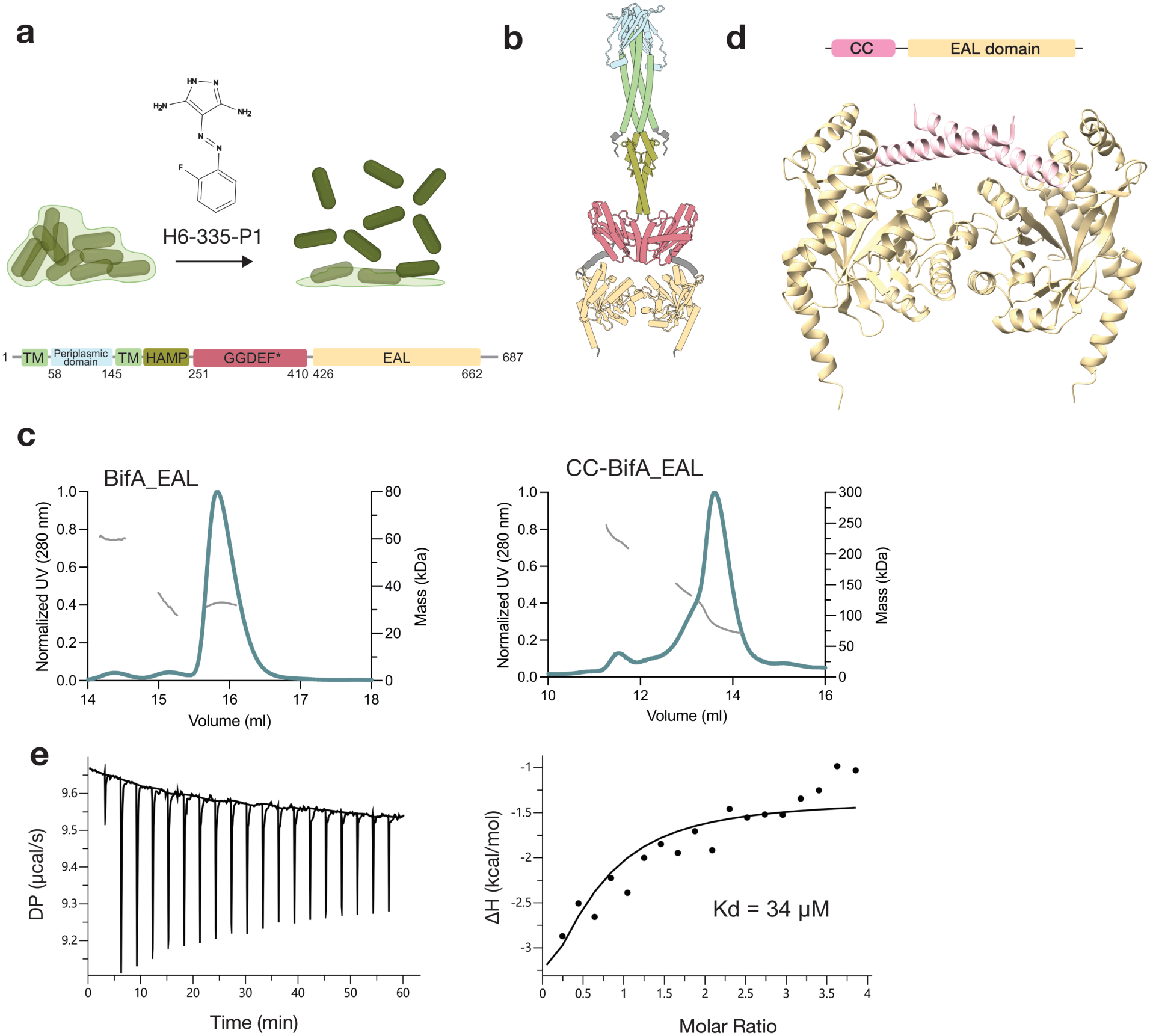
H6-335-P1 binds with micromolar affinity to a dimer of the BifA EAL domain. **a)** Chemical structure of H6-335-P1 and schematic representation of H6-335-P1-mediated biofilm dispersal. Domain architecture of full-length BifA (687 residues), indicating the degenerate GGDEF domain (GGDEF*, residues 251–410) and the EAL domain (residues 426–662) (bottom). **b)** AlphaFold 3 model of the full-length BifA dimer, coloured according to the domain architecture shown in (a). **c)** Size-exclusion chromatography coupled to multi-angle light scattering (SEC–MALS) of the isolated BifA EAL domain (BifA_EAL_, left) and a construct with an N-terminal coiled coil fused to the EAL domain (CC-BifA_EAL_, right). Normalised UV absorbance at 280 nm (teal, left axis) and molar mass across the elution peaks (grey, right axis) are shown. **d)** Domain architecture (top) and structural model (bottom) of CC-BifA_EAL_, with the N-terminal coiled coil (CC, pink) connecting the two EAL domains (wheat). **e)** Isothermal titration calorimetry (ITC) of H6-335-P1 binding to CC-BifA_EAL_. Left, raw heat traces for successive ligand injections. Right, integrated heats fitted to a single-site binding model with the stoichiometry fixed at 0.5 ligand molecules per protomer (one per dimer), yielding an apparent dissociation constant (*K*_d_) of 34 µM.

Genetic and biochemical analyses identified the c-di-GMP-dependent phosphodiesterase BifA as the target of H6-335-P1^6,9^. In many bacteria, the global second messenger c-di-GMP regulates the transition between motility and biofilm formation. High intracellular c-di-GMP concentrations generally inhibit motility and promote surface adhesion and exopolysaccharide production, whereas low concentrations favour motility and biofilm dispersal^10,11^. c-di-GMP is synthesised from two molecules of GTP by diguanylate cyclases containing GGDEF domains, and degraded by phosphodiesterases containing EAL or HD-GYP domains^12–14^. In *P. aeruginosa*, BifA is one of the major phosphodiesterases responsible for maintaining c-di-GMP homeostasis^15^. Deletion of *bifA* alone leads to elevated intracellular c-di-GMP levels and a pronounced hyperbiofilm phenotype^16^. BifA is an integral membrane protein comprising a periplasmic sensor domain, two transmembrane segments, a HAMP domain and a cytoplasmic GGDEF–EAL module (Fig. 1a,b). The EAL domain catalyses c-di-GMP degradation, whereas GTP binding to the degenerate GGDEF domain promotes BifA dimerisation and activity^17^.

BifA controls *P. aeruginosa* biofilm formation and dispersal by regulating c-di-GMP and by directly interacting with components of the Pel polysaccharide synthesis machinery^17^. The environmental signal to which the periplasmic domain may respond remains unknown. BifA activity is controlled by the small effector protein HecE, whose stochastic expression generates heterogeneous populations of motile and surface-adhering cells during *P. aeruginosa* surface colonisation^9^. HecE binds directly to BifA and inhibits its phosphodiesterase activity, thereby promoting sessility and biofilm formation^9^. Conversely, the small molecule H6-335-P1 stimulates BifA activity *in vivo*^6,9^ and enhances c-di-GMP hydrolysis by purified BifA *in vitro*^9,18^. Thus, BifA is subject to opposing regulation by a protein inhibitor and a small-molecule agonist. However, the molecular mechanism by which H6-335-P1 stimulates BifA activity remained unknown.

EAL domains adopt an αβ(βα)_7_ barrel fold and catalyse c-di-GMP hydrolysis using Mg^2+^ or Mn^2+^ as cofactors^13,19^. Substitution of these ions with Ca^2+^ or Zn^2+^ can inhibit activity^19,20^. However, the exact activation mechanism and the number of metal ions required for catalysis remain unclear. Initial studies suggested a single-metal mechanism^21^, whereas subsequent structures of substrate-bound complexes revealed two divalent metal ions at the canonical M1 and M2 sites^22^. Structures containing the linear hydrolysis product pGpG revealed an additional metal-binding site adjacent to the cleaved phosphodiester bond, suggesting that a third metal ion may contribute to transition-state stabilisation^19^.

Although each EAL monomer contains a complete substrate-binding site, phosphodiesterase activity generally requires dimerisation^23^. Isolated EAL domains can exist in a concentration-dependent monomer–dimer equilibrium^23^, whereas in full-length phosphodiesterases, accessory domains can promote or stabilise EAL dimerisation^17,23^. The isolated, nucleotide-free BifA EAL domain crystallised as a dimer (PDB 8ARV)^9^. An AlphaFold model^24,25^ of full-length BifA predicts a dimer extending from the periplasmic domain through the transmembrane segments to the cytoplasmic GGDEF–EAL module, with a buried surface area of 5,200 Å^2^ per protomer (Fig. 1b). The canonical EAL dimerisation interface involves helices α5 and α6 and loop 6, which structurally couples the dimer interface to the active site. Conserved residues in helix α6 contribute to intersubunit interactions that stabilise distinct dimer conformations^9,23^. Loop 6 contains the highly conserved DDFG(T/S)GYSS motif, in which two aspartate residues participate in the coordination of active-site metal ions^19,22,23^. Substitutions of these residues abolish or severely reduce phosphodiesterase activity^21,22^. A conserved glutamate in the adjacent β4–α4 loop (E551 in BifA), termed the anchoring glutamate, stabilises loop 6 at the dimer interface^23^. EAL dimerisation has been proposed to promote the folding of loop 6 into the substrate-binding pocket, thereby positioning its metal-coordinating residues for catalysis^19,26^. Previously characterised EAL dimers predominantly exhibit twofold symmetry, with both protomers adopting equivalent conformations^9,19,23,27^. Whether this symmetry is maintained throughout the catalytic cycle remains unclear.

Here we investigate the interaction of H6-335-P1 with BifA and use the compound as a chemical tool to probe the molecular mechanism of phosphodiesterase activation. We show that a single H6-335-P1 molecule binds within an amphipathic pocket at the EAL dimer interface. Our structures reveal an asymmetric rearrangement of the dimer in which the anchoring glutamate E551 of one protomer moves into the active site, where it coordinates an additional Mg^2+^ ion together with D579 of loop 6. A systematic survey of deposited EAL-domain structures identifies this asymmetric metal-coordinating configuration as previously unobserved. We further demonstrate that the stimulatory effect of H6-335-P1 extends to other EAL phosphodiesterases. These findings identify E551 as a critical switch linking the dimer interface to the catalytic centre and suggest that phosphodiesterase activation may involve an asymmetric conformation.

## Results

### H6-335-P1 binds to a dimer of the BifA EAL domain with micromolar affinity

Previous work showed that H6-335-P1 stimulates the phosphodiesterase activity of a purified BifA GGDEF–EAL fragment *in vitro*, demonstrating that the compound acts directly on the enzyme as an agonist^9,18^. However, its binding site, stoichiometry and affinity, as well as the molecular mechanism underlying catalytic activation, remained unknown.

To investigate whether H6-335-P1 binds to the isolated EAL domain of BifA (BifA_EAL_), we first characterised its oligomeric state by SEC–MALS. BifA_EAL_ eluted predominantly as a species with an estimated molecular mass of 30 kDa, consistent with a monomer. This species accounted for approximately 94% of the eluted protein by mass (Fig. 1c).

Because size-exclusion chromatography dilutes samples and separates protein from unbound ligand, we also examined BifA_EAL_ by sedimentation velocity analytical ultracentrifugation (AUC)^28^. In the absence of H6-335-P1, the predominant species sedimented at approximately 2.3 S at all protein concentrations tested (16.5, 33 and 66 µM), consistent with a monomer (Supplementary Fig. 1). A minor population sedimenting at approximately 3.1 S accounted for 2.2%, 10.1% and 15.5% of the total signal at 16.5, 33 and 66 µM, respectively. This sedimentation coefficient lies between that of the monomer and that expected for a dimer (3.5–3.7 S), consistent with a reversible monomer–dimer equilibrium. Addition of H6-335-P1 increased the fraction of the faster-sedimenting population to 6.1%, 22.0% and 37.1%, respectively (Supplementary Fig. 1 and Supplementary Table 1). Together, these results suggest that H6-335-P1 promotes self-association of BifA_EAL_, although the monomer remains the predominant species under all conditions tested.

As the monomer–dimer equilibrium of BifA_EAL_ complicates the determination of ligand-binding affinity, we sought to stabilise the dimeric form. In full-length BifA, neighbouring domains likely promote EAL dimerisation. To mimic this effect, we fused a parallel coiled-coil-forming helix derived from GCN4 to the N-terminus of BifA_EAL_ (CC-BifA_EAL_). SEC–MALS analysis showed that CC-BifA_EAL_ eluted predominantly as a species with an estimated molecular mass of 82 kDa, consistent with a dimer. This species accounted for 66% of the eluted protein, with the remaining fraction corresponding to higher-order oligomers (Fig. 1c,d). We used the dimeric fraction to determine the binding affinity of H6-335-P1 by isothermal titration calorimetry (ITC). As the binding stoichiometry could not be reliably determined from the isotherm, it was fixed at one H6-335-P1 molecule per dimer, yielding an apparent dissociation constant (*K*_d_) of 34 µM (Fig. 1e). Together, these results demonstrate that H6-335-P1 binds directly to the dimeric EAL domain independently of the accessory domains of BifA and suggest that ligand binding favours EAL dimerisation.

### H6-335-P1 binds a conserved amphipathic pocket linking the dimer interface to the active site

To determine the structural basis of H6-335-P1 binding, we crystallised BifA_EAL_ in the presence of H6-335-P1 and determined the structure at 1.48 Å resolution (Fig. 2a–g and Supplementary Table 2). As in the previously determined structure without H6-335-P1 (PDB 8ARV)^9^, BifA_EAL_ crystallised as a dimer through the canonical EAL interface comprising helices α5, α6 and loop 6 (Fig. 2a and Supplementary Fig. 2)^19,23,26^. Positive difference electron density at this interface supported the placement of a single H6-335-P1 molecule in a pocket formed by both protomers (Fig. 2b). The diaminopyrazole ring contacts S585 and the anchoring glutamate E551 of protomer A, and its two ring nitrogens lie at distances compatible with cation–π interactions with F580 of both protomers. F580 and S585 belong to the conserved DDFG(T/S)GYSS motif of loop 6, whereas E551 is located in the adjacent β4–α4 loop (Fig. 2c). Thus, the diaminopyrazole ring of H6-335-P1 engages highly conserved structural elements that link the EAL dimer interface to the active site.

**Figure 2.**
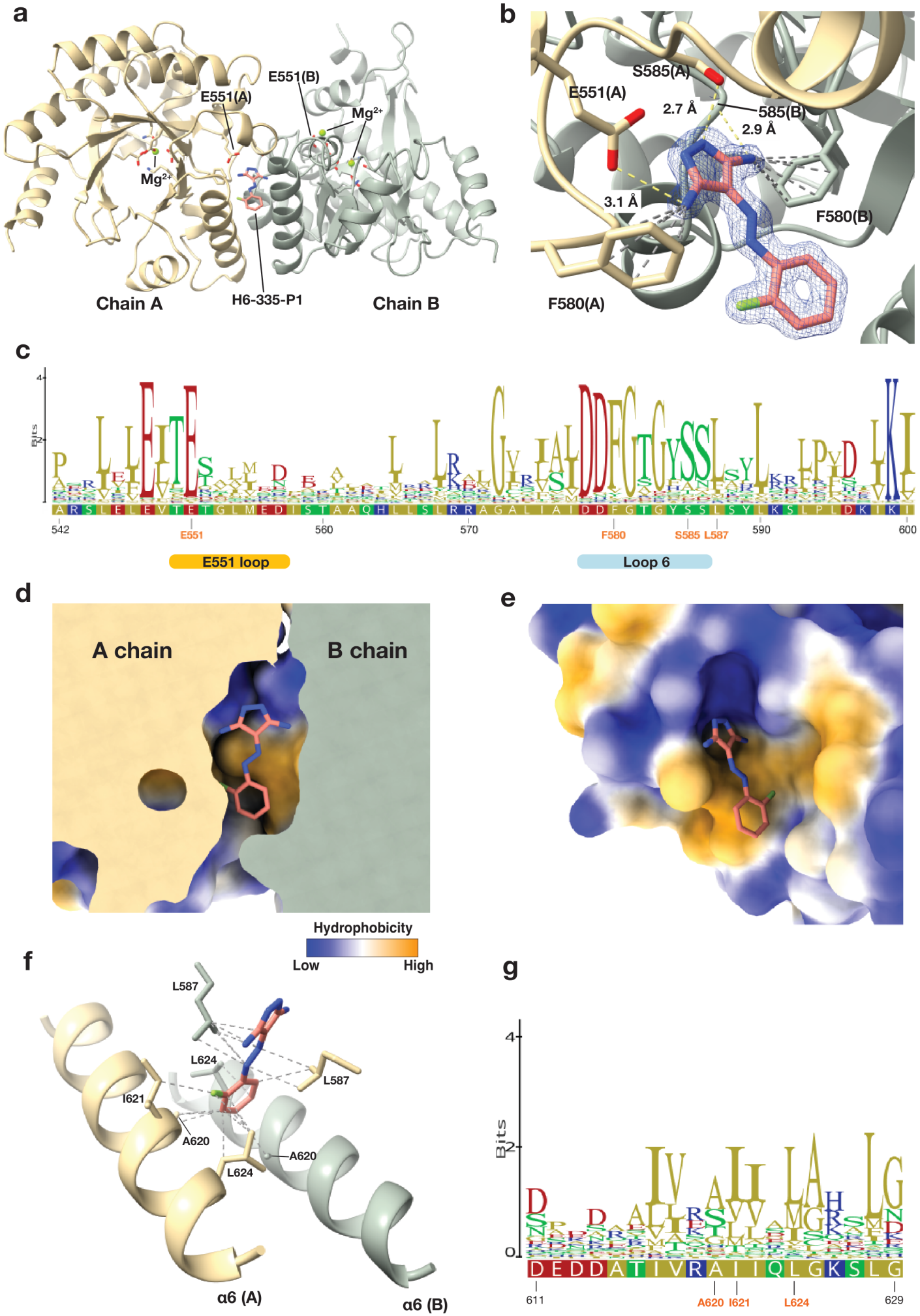
H6-335-P1 binds a conserved, amphipathic pocket at the interface of an EAL domain dimer. **a)** Overview of the EAL domain dimer with chains A and B in wheat and pale green, respectively. H6-335-P1 (salmon) sits at the dimer interface. Mg^2+^ ions are shown as light green spheres, and the conserved anchoring glutamate E551 is labelled in each chain. **b)** Close-up of the H6-335-P1 binding site with the electron density of the ligand (2F_o_–F_c_ map contoured at 1.0 σ). Yellow dashed lines indicate interactions of H6-335-P1 with E551 and S585 of chain A and with the backbone of S585 of chain B. Grey dashed lines indicate distances compatible with cation–π interactions with F580 of both chains. Distances are in Å. **c)** Conservation logo of BifA residues 542–600, generated from an alignment of more than 60,000 EAL domain sequences. E551, F580, S585 and L587 are labelled. The orange and light blue bars mark the β4–α4 loop containing E551 and loop 6, respectively. **d)** Cross-section through the surface of the dimer showing H6-335-P1 in its pocket between chains A and B, coloured by hydrophobicity from low (blue) to high (orange). The diaminopyrazole ring contacts the polar region of the pocket, whereas the fluorophenyl ring occupies the hydrophobic region. **e)** Surface view of the H6-335-P1 binding pocket, coloured as in (d). **f)** The α6–α6 interface (chain A in wheat, chain B in pale green) with residues contributing to the hydrophobic part of the pocket, L587, A620, I621 and L624, shown as sticks. Dashed lines indicate contacts within 4 Å. **g)** Conservation logo of BifA residues 611–629 (α6) from an alignment of more than 60,000 EAL domain sequences, showing conservation of the hydrophobic character at A620, I621 and L624 despite limited overall conservation.

Analysis of the ligand-bound BifA structure revealed that H6-335-P1 occupies an amphipathic pocket at the dimer interface, with each moiety of the ligand matched to a pocket region of distinct chemical character (Fig. 2d,e). Whereas the diaminopyrazole group is positioned at the polar side of the pocket, formed by the highly conserved loop 6 together with E551 from the β4–α4 loop, the fluorophenyl ring is buried within a hydrophobic pocket between the α6 helices of the two chains. This part of the binding pocket is surrounded by L587, A620, I621 and L624 (Fig. 2f). Although the residues forming this hydrophobic pocket are not strictly conserved, their hydrophobic character is largely maintained across the EAL sequences analysed (Fig. 2g) and likely contributes to dimer stability of EAL domain proteins in general and to the interaction with the fluorophenyl ring of H6-335-P1 in BifA.

The distinct sub-pockets occupied by H6-335-P1 are consistent with the structure–activity relationships of the compound series. Systematic modification of the scaffold revealed that the diaminopyrazole ring is essential for activity. Alkylation or acylation of its ring nitrogens, or their replacement by oxygen, abolished activity. By contrast, the aryl ring tolerates only small substituents, with the ortho-fluoro derivative showing the greatest potency in the series^7^. The structure provides a rationale for these findings. The essential diaminopyrazole moiety interacts with the highly conserved residues E551, F580 and S585, while the aryl ring occupies a small hydrophobic cavity whose dimensions explain the limited tolerance for ortho substitutions. Together, these observations lend support for the diaminopyrazole ring being the key functional moiety, engaging directly with the catalytic machinery of the EAL domain rather than acting through an accessory surface.

### H6-335-P1 binding is associated with an asymmetric rearrangement of the EAL dimer

Ligand binding is accompanied by a broader reorganisation of the dimer. Superposition of the apo (PDB 8ARV) and H6-335-P1-bound structures on their A chains revealed a rigid-body reorientation of protomer B by 32°, accompanied by a shift of 5.8 Å along the rotation axis (Fig. 3a). The α6 helices remain packed against each other in both structures, although their contacts along the dimer interface change. Whereas the apo α6–α6 interface is stabilised predominantly by hydrophobic contacts, K591 and D614 from opposing chains form an interchain salt bridge in the ligand-bound structure (Fig. 3b). This interaction connects the N-termini of the α6 helices to a region near loop 6, thereby slightly bending the two helices (Fig. 3c). In the apo dimer, the two loops 6 are held in equivalent positions by a network of three hydrogen bonds involving E551 and S586. Ligand binding disrupts this network and shifts loop 6 from an extended into a more compact conformation, so that the two E551 residues no longer occupy equivalent positions at the interface (Fig. 3c). Local changes at the ligand-binding site are therefore coupled to a reorganisation of the dimer interface that renders the two chains non-equivalent, and we refer to this structure below as the asymmetric complex.

**Figure 3.**
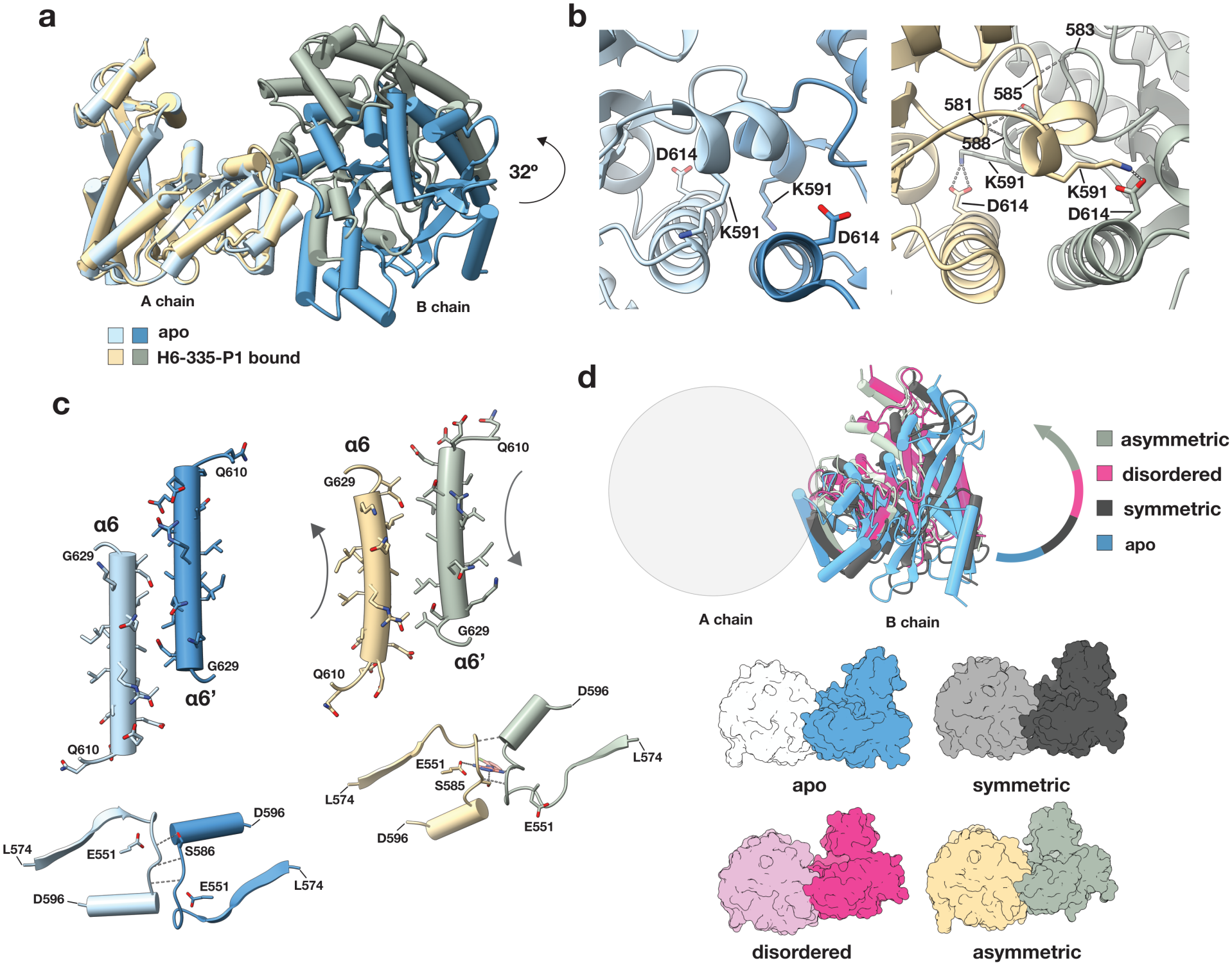
Binding of H6-335-P1 rearranges the BifA EAL dimer interface. The apo structure of the BifA EAL domain (PDB 8ARV) is shown in blue, with chain A in light blue and chain B in dark blue. Chains A and B of the asymmetric H6-335-P1-bound structure are shown in wheat and pale green, respectively. **a)** Superposition of the apo and H6-335-P1-bound dimers on their A chains. Chain B is rotated by approximately 32°, with a translation of 5.8 Å along the rotation axis, relative to its position in the apo dimer, while the α6–α6 interface is retained. **b)** Close-up of the α6 region in the apo (left) and H6-335-P1-bound (right) dimers. In the ligand-bound state, K591 and D614 of opposing chains form an interchain salt bridge (dashed lines) that connects the N-terminus of helix α6 in one chain to the loop 6 extension of the other. **c)** Remodelling of the α6–α6 interface (top) and of loop 6 (bottom) between the apo (left) and H6-335-P1-bound (right) forms. In the ligand-bound structure, the two α6 helices bend into a tighter configuration (arrows) and loop 6 changes from an extended to a more compact conformation. Selected residues are shown as sticks and hydrogen bonds as dashed lines. **d)** Orientations of chain B in the apo, symmetric, disordered and asymmetric structures after superposition on chain A (grey disc, top), with surface representations of each dimer below. The symmetric and disordered structures are two further H6-335-P1-bound crystal forms. The arrow shows the ordered series of orientations from apo through the symmetric and disordered to the asymmetric structure.

We determined two additional crystal structures of the BifA EAL domain in the presence of H6-335-P1. Both crystallised with two chains forming the canonical EAL dimer, with H6-335-P1 occupying the same pocket at the interface (Fig. 3d). In one, the dimer adopts the symmetric arrangement typically observed in EAL domains, while H6-335-P1 retains contacts similar to those in the asymmetric complex (Supplementary Fig. 3a). In the other, the β4–α4 loop containing E551 lacks interpretable electron density in protomer A, indicating that it is disordered and samples multiple conformations (Supplementary Fig. 3b). We refer to these as the symmetric and disordered complexes. A per-residue comparison of the two chains within each structure quantifies these differences (Supplementary Fig. 3c). In the apo structure and the symmetric complex, the Cα positions of the two chains differ by less than 2 Å along the entire chain. In the asymmetric complex, deviations reach approximately 7 Å in the β4–α4 loop and 5 Å in loop 6, with smaller differences of about 3 Å in the helix spanning residues 472–482. In the disordered complex, this helix already deviates by about 2 Å, intermediate between the symmetric and asymmetric complexes.

Comparison of protomer B across the four structures reveals an ordered series of orientations rather than random positions, progressing from the apo structure through the symmetric and loop-disordered complexes to the asymmetric complex (Fig. 3d). Together, the four structures support a model in which the BifA EAL dimer interconverts between symmetric and asymmetric arrangements through rearrangements of loop 6 and the β4–α4 loop, with the asymmetric complex at one end of this range. Because both loops line the active site, we next asked whether the two active sites of the asymmetric dimer also differ.

### H6-335-P1 repositions a conserved metal-binding glutamate in the active site

The two active sites of the asymmetric complex show pronounced differences (Fig. 4a). In protomer A (Fig. 4a, left), the β4–α4 loop points towards the dimer interface, as typically observed in EAL domains, with E551 in contact with the diaminopyrazole ring of H6-335-P1. In protomer B, the same loop extends towards the active site at the centre of the β-barrel, displacing the Cα atom of E551 by 4.91 Å and placing its side chain within the active site, where it coordinates an additional Mg^2+^ ion together with D579 (Fig. 4a, right). The metal ion was identified from a positive difference electron-density peak, with octahedral coordination geometry and coordination distances of 2.0–2.2 Å supporting its assignment as Mg^2+^ (Fig. 4b)^29,30^. No corresponding ion is present in the active site of protomer A. In one protomer of the asymmetric complex, the conserved anchoring glutamate is therefore diverted from its canonical role at the dimer interface and instead creates an additional metal-binding site.

**Figure 4.**
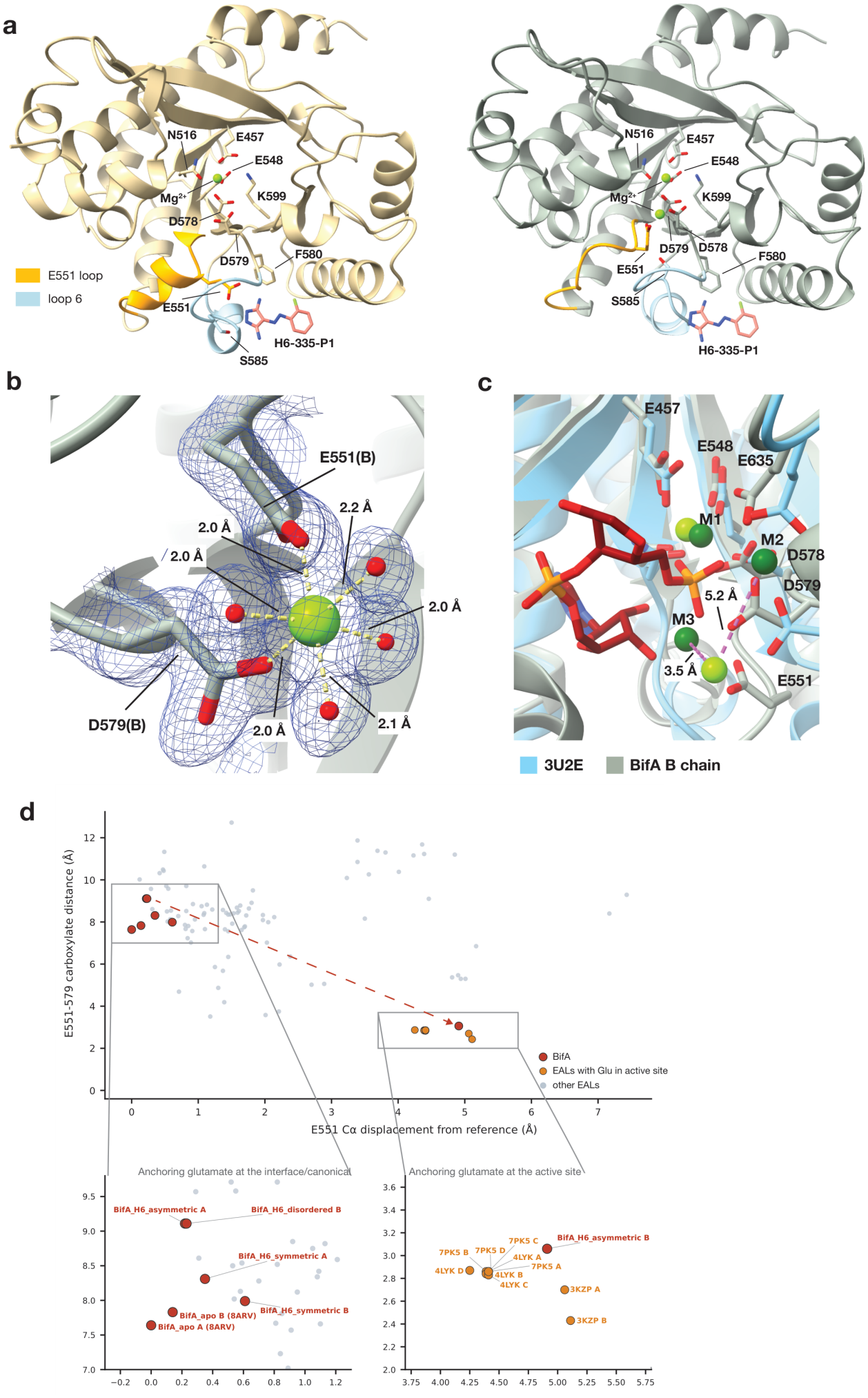
In the asymmetric complex, the anchoring glutamate of one chain moves into the active site and coordinates an additional Mg^2+^. a) Active sites of chain A (wheat, left) and chain B (pale green, right) with H6-335-P1 and Mg^2+^ ions (light green spheres). Active-site residues, E551 and the ligand-contacting residues F580 and S585 are shown as sticks. The β4–α4 loop (E551 loop) is coloured orange and loop 6 light blue. In chain A, E551 lies at the dimer interface and contacts H6-335-P1, whereas in chain B it points into the active site. b) Close-up of the additional Mg^2+^ in the active site of chain B, coordinated by E551 and D579 and by water molecules (red spheres) in an octahedral arrangement, with coordination distances of 2.0 to 2.2 Å. The electron density is shown as a 2F_o_–F_c_ map contoured at 1.0 σ. c) Superposition of the active site of BifA chain B (pale green) and that of PdeA (PDB 3U2E, light blue), which contains pGpG (dark red, phosphates in orange) and three metal ions, M1 to M3 (dark green spheres). BifA chain B contains two Mg^2+^ ions (light green). The additional Mg^2+^ lies 3.5 Å from M3 and 5.2 Å from M2 of 3U2E. d) Position of the anchoring glutamate across EAL-domain structures, shown as the Cα displacement of the glutamate equivalent to E551 relative to apo BifA (PDB 8ARV, chain A) on the x-axis and the shortest distance between the carboxylate groups of the residues equivalent to E551 and D579 on the y-axis. The plot shows the 106 of 150 chains in which both the glutamate and the aspartate were resolved. BifA chains are shown in red, other chains with the glutamate in the active site in orange and the remaining chains in grey. The boxed regions are enlarged below.

To determine whether the additional metal ion occupies a previously described metal-binding site, we superimposed the asymmetric complex on the pGpG-bound EAL domain of PdeA from *Caulobacter crescentus* (CC3396; PDB 3U2E), which contains three modelled Mg^2+^ ions at the positions described for the three-metal centre^19^ (Fig. 4c). The M1 ions coincide in the two structures, whereas the M2 site is unoccupied in BifA, consistent with the absence of the nucleotide substrate. M2 has only two protein ligands and completes its coordination sphere with a non-bridging oxygen of the scissile phosphate and ordered water molecules. The additional ion in BifA lies 3.5 Å from the M3 metal and 5.2 Å from the M2 metal in 3U2E. The coordination environments also differ. In the PdeA-pGpG complex, the third metal is coordinated exclusively by water molecules and oxygen atoms of pGpG, whereas the additional ion in BifA is coordinated by E551, D579 and ordered waters, without a nucleotide contribution. Thus, repositioning of the anchoring glutamate creates a distinct metal-binding site that can be occupied in the absence of substrate.

### H6-335-P1 captures a rare active-site conformation of E551

The glutamate E551 is among the most highly conserved residues of EAL-domain phosphodiesterases. This residue is essential for catalysis and its displacement into the active site, where it coordinates an additional magnesium ion, is likely to have functional consequences. E551 directly links the agonist-binding site to the catalytic centre, suggesting that its repositioning may underlie H6-335-P1-mediated stimulation of BifA. Our structures alone cannot establish whether this arrangement is unique to BifA or has also been observed in other EAL domains. We therefore systematically examined the position of the anchoring glutamate in all EAL-domain structures deposited in the Protein Data Bank^31^.

We analysed 78 PDB entries alongside the three BifA structures reported here, yielding a total of 150 EAL polypeptide chains, as several entries contain multiple molecules in the asymmetric unit. Each chain was superimposed on the rigid αβ(βα)_7_ core of apo BifA (8ARV, chain A), which served as the reference. For each chain, the residues equivalent to BifA E551 and D579 were identified by profile alignment, ensuring that their assignment was independent of conformation. We then measured two distances for each chain. The first was the distance of the anchoring glutamate Cα atom relative to its position in the reference structure. This value corresponds to the movement of the loop containing E551. The second distance was the shortest carboxylate-to-carboxylate distance between the equivalent residue of E551 and the equivalent of D579, which has a stable position in the active site. This distance indicates whether the anchoring glutamate is oriented towards the active site or not (Fig. 4d).

The residue corresponding to E551 is almost invariant across the family, occurring in 148 of the 150 chains, with valine at this position in both chains of PDB 5HXG. In six of the 148 chains, the anchoring glutamate was not resolved, leaving 142 chains (95%) in which the glutamate position could be determined. Residue D579 was found to be more variable. Among the 146 chains in which this residue is resolved, 110 (75.3%) contain aspartate, while the remaining chains contain asparagine (15), glutamine (15) or arginine (6). Both distances could thus be measured in 106 chains (Fig. 4d).

Plotting the two measurements together reveals the conformational landscape of the anchoring glutamate across the protein family, with three main groups. Two of the 106 chains show Cα displacements of approximately 7 Å (Fig. 4d). In the largest group, comprising 75 chains from 44 entries, the glutamate remains close to its reference position (0 to 2.9 Å) and distant from the residue equivalent to D579 (3.5 to 12.7 Å), oriented towards the dimer interface. In a second group of 20 chains from seven entries, most displacements lie between 3.5 and 5.0 Å. The glutamate carboxylate remains distant from D579, indicating that movement of the segment does not reposition the side chain within the active site. Only the third group, comprising 11 chains, combines glutamate displacement (4.3 to 5.1 Å) with proximity to D579 (2.4 to 3.1 Å), consistent with positioning in the active site. Within the first group, a few chains exhibit intermediate carboxylate distances (3.5 to 4.9 Å) despite little or no displacement of the anchoring glutamate backbone. These distances reflect either changes in the glutamate side-chain rotamer or displacement of the segment containing the residue equivalent to D579.

The group with the anchoring glutamate in the active site is markedly more compact, spanning less than 1 Å along either axis. By contrast, the group with the glutamate at the interface spans more than 9 Å in carboxylate distance, with backbone displacements of up to approximately 3 Å. The more common interface conformation thus forms a broad ensemble, whereas the active-site conformation is consistent with a stabilised state. The 11 chains in this group represent only three different proteins. These are PdeL in its active R-state (4LYK, 7PK5), the *Listeria monocytogenes* protein represented by PDB 3KZP, and chain B of the asymmetric BifA-H6-335-P1 complex^23,32^. This conformation is therefore not unique to BifA. The convergence of three distinct proteins on the same narrowly defined geometry identifies the active-site conformation as a discrete conformational state shared across EAL domains.

By contrast, chain A of the asymmetric complex falls within the majority group, alongside both chains of apo BifA, both chains of the symmetric complex and chain B of the disordered complex. The asymmetric complex is therefore the only entry in the dataset whose two chains occupy different groups. It is further distinguished by metal coordination. None of the other structures contains an ion at this site alongside the anchoring glutamate, making chain B of the asymmetric complex the only observed case in which this nearly invariant residue completes a metal site. The occurrence of the same glutamate conformation in the active R state of PdeL suggests that its rarity may reflect the predominance of basal, inactive states among deposited EAL-domain structures. Thus, a single conserved residue can occupy either the dimer interface or the catalytic centre, providing a structural link through which regulatory changes can directly communicate with the active site of these enzymes.

### H6-335-P1 selectively stimulates EAL phosphodiesterases from different bacteria

To assess the conservation of the H6-335-P1-binding pocket across EAL phosphodiesterases, we analysed 150 EAL-domain sequences using ConSurf^33^ and mapped per-residue conservation onto the structure of the H6-335-P1-bound BifA_EAL_ dimer (Fig. 5a). The αβ(βα)_7_ TIM-barrel-like core is the most conserved part of the fold, particularly the β-strands and loops containing active-site residues. Interestingly, the two surfaces forming the H6-335-P1-binding pocket differ in their degree of conservation. Loop 6, which carries the DDFG(T/S)GYSS motif and contacts the diaminopyrazole ring, is as highly conserved as the β-barrel core, whereas the α6 helices, against which the fluorophenyl ring packs, are only moderately conserved. This observation raised the question of whether H6-335-P1 could stimulate other EAL phosphodiesterases despite sequence variability at the dimer interface.

**Figure 5.**
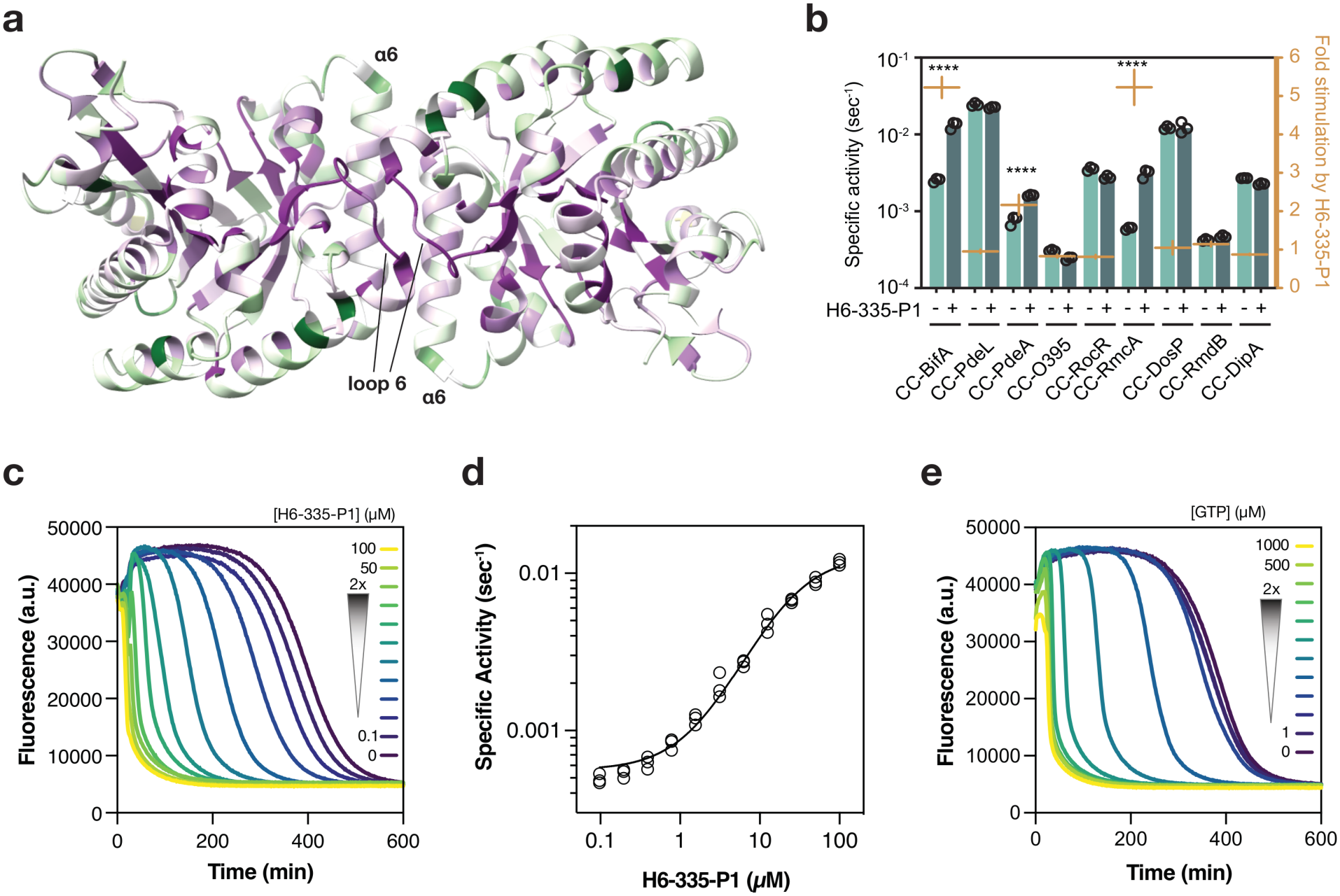
H6-335-P1 stimulates a subset of EAL phosphodiesterases. **a)** Per-residue conservation from a ConSurf analysis of 150 EAL-domain sequences mapped onto the BifA EAL dimer, with the most conserved and most variable residues coloured purple and green, respectively. Loop 6 and α6, which form the dimer interface and the H6-335-P1 pocket, are indicated. **b)** Specific activity of the EAL domains of nine phosphodiesterases (CC-BifA, CC-PdeL, CC-PdeA, CC-O395, CC-RocR, CC-RmcA, CC-DosP, CC-RmdB and CC-DipA), fused to an N-terminal coiled coil, in the absence and presence of H6-335-P1 (left axis, bars with points showing three individual replicates), with the fold stimulation by H6-335-P1 overlaid (right axis, orange). Differences were assessed by two-way ANOVA followed by Tukey’s multiple comparisons test. **** denotes an adjusted *P* value < 0.0001. **c)** Kinetic measurements of c-di-GMP hydrolysis by the BifA GGDEF–EAL construct monitored with the cdGreen2 fluorescence sensor^18^, over a twofold dilution series of H6-335-P1 from 100 µM to 0.1 µM and without H6-335-P1 (0). Curves were fitted to three replicate measurements. The decrease in fluorescence reflects consumption of c-di-GMP. **d)** Specific activity calculated from the time courses in (c) as a function of H6-335-P1 concentration, fitted to give an EC_50_ of 23 µM. Individual replicates are shown. **e)** Kinetic measurements as in (c), over a twofold dilution series of GTP from 1 mM to 1 µM and without GTP (0), recorded in the absence of H6-335-P1. GTP stimulates c-di-GMP hydrolysis in a concentration-dependent manner, consistent with activation through the degenerate GGDEF domain.

To address this question, we selected 15 additional EAL domains from phylogenetically diverse bacteria that retain the catalytic residues and the conserved loop 6 motif. Each was fused to the same GCN4-derived coiled coil used for BifA, with domain boundaries defined as described for BifA (Fig. 1d and Supplementary Table 3). Eight constructs yielded soluble protein and were tested *in vitro* using cdGreen2, a fluorescent biosensor for c-di-GMP^18^ that reports c-di-GMP hydrolysis through a decrease in fluorescence. H6-335-P1 stimulated two of these enzymes, PdeA from *Caulobacter crescentus*^34^ and RmcA from *Pseudomonas aeruginosa*^35,36^, increasing their activity by approximately twofold and fivefold, respectively. The stimulation of RmcA matched the fivefold increase observed for BifA (Fig. 5b). Thus, conservation of the catalytic residues and loop 6 alone is insufficient to predict responsiveness to H6-335-P1, suggesting that sequence variability within the α6 helices may contribute to its selectivity.

To quantify H6-335-P1-mediated activation of BifA, we used a GGDEF–EAL construct (BifA_GGDEF–EAL_) to monitor c-di-GMP hydrolysis (Fig. 5c). Measuring specific activity over a range of H6-335-P1 concentrations at a fixed enzyme concentration yielded a half-maximal activating concentration (EC_50_) of 23 µM (Fig. 5d), comparable to the apparent dissociation constant (*K*_d_ = 34 µM) determined by ITC for CC-BifA_EAL_ (Fig. 1e). This agreement is consistent with activation being coupled to occupancy of the H6-335-P1-binding site.

The GGDEF domain of BifA is degenerate and lacks diguanylate cyclase activity but retains the ability to bind GTP with micromolar affinity^17^. In the absence of H6-335-P1, GTP increased the activity of BifA_GGDEF–EAL_ in a concentration-dependent manner (Fig. 5e), in agreement with the previously reported stimulation of BifA phosphodiesterase activity by GTP^17^. Degenerate GGDEF domains of this type act as GTP sensors that regulate the adjacent EAL domain, as described for CC3396 from *C. crescentus* and for RbdA and RmcA from *P. aeruginosa*, in which GTP binding is proposed to release the EAL domains and allow them to adopt a catalytically competent dimeric arrangement^37–39^. H6-335-P1 and GTP therefore activate BifA through distinct binding sites, the EAL dimer interface and the degenerate GGDEF domain, respectively, suggesting that both ligands favour the formation of a catalytically competent EAL dimer.

## Discussion

In this study we demonstrate that the key anchoring glutamate of EAL domain proteins can adopt two distinct positions within the dimer. In the vast majority of EAL structures it lies at the dimer interface, where it stabilises loop 6^23^. Substitution of this residue abolishes activity^21^. In chain B of the BifA-H6-335-P1 complex, however, E551 is repositioned within the active site, where it helps coordinate an additional magnesium ion. The repositioning of E551 therefore couples the state of the dimer interface to the composition of the catalytic metal centre. Catalysis in EAL phosphodiesterases is thought to involve three metal ions with distinct roles. M1 and M2 form the binuclear centre that generates the nucleophile and activates the phosphate, whereas M3 lies close to the bond undergoing hydrolysis and has been proposed to stabilise the developing negative charge^19^. Our findings may help explain an unresolved feature of this enzyme family. Substrate-bound structures have been reported in which M1 and M2 are occupied by magnesium or manganese, yet a bound c-di-GMP substrate molecule remains intact (BlrP1 with Mn^2+^, PDB 3GG0^40^; TBD1265/TdEAL with Mg^2+^, PDB 3N3T^22^). It remains unclear why the substrate is still intact despite prolonged contact with the enzyme. Our observations suggest that dimerisation alone may be insufficient for catalysis and that release of the anchoring glutamate from the interface, followed by its recruitment into the active site, represents an additional activation step.

The additional metal occupies a position distinct from those previously described. We favour the interpretation that it represents M3 in a pre-loaded state rather than a new metal-binding site. In the pGpG-bound CC3396 EAL domain (PDB 3U2E), M3 is coordinated exclusively by water molecules and the bound nucleotide, without direct coordination by protein residues^19^. Thus, this site cannot form before substrate binding, and how the metal reaches it had remained unresolved. The metal ion observed in the BifA structure offers a plausible explanation. It is coordinated by the repositioned E551 and D579, only 3.5 Å from the established M3 position, with no steric barrier between the two sites. Repositioning of the anchoring glutamate could thus create a transient staging site that recruits the metal before substrate binding. The nucleotide could subsequently take over its coordination during catalysis, linking activation to M3 pre-loading. This model would also explain why the arrangement has not been observed previously. The staging site exists only while the glutamate is displaced from the interface, and by the time the product is formed, the metal would have moved from the staging site to M3. Delivery of a metal to the active site through a conformational change would represent a previously undescribed mode of regulation in this enzyme family. However, despite extensive attempts, we were unable to obtain a structure containing H6-335-P1 together with substrate or product. We could therefore not directly observe metal transfer to the catalytic position or establish the consequences of the rearrangement for catalysis.

H6-335-P1 acts on the glutamate switch by binding to a pocket formed between the two chains, which does not exist in the monomer. In the AUC experiments, H6-335-P1 increased the fraction of the faster-sedimenting population, consistent with enhanced self-association of BifA_EAL_, although the protein remained predominantly monomeric at the concentrations examined. The EC_50_ for activation of the GGDEF–EAL construct (23 µM) is comparable to the *K*_d_ measured by ITC for the coiled-coil construct (34 µM).

BifA is active in the absence of H6-335-P1, and the compound enhances this basal activity, consistent with an equilibrium shift towards a pre-existing active state. H6-335-P1 also binds to a symmetric dimer and to a third form in which the β4–α4 loop is disordered. Although the absence of lattice contacts involving either the β4–α4 loop or loop 6 in any of the structures argues against a direct crystal-packing effect on these loops, an influence of crystal packing on the relative orientations of the two protomers cannot be excluded. Furthermore, while the orientations of protomer B across the four structures follow an ordered progression, whether these structures represent intermediates along the activation pathway remains unclear. Determining the relative populations of these conformations in solution and how they are affected by H6-335-P1 binding will require solution studies such as NMR.

In *E. coli* PdeL, the anchoring glutamate E235 switches between two distinct positions depending on the activation state of the enzyme. In the more active R state, E235 contacts the active-site aspartate D263, equivalent to D579 in BifA, whereas in the inactive T state, it disengages from D263 and instead contacts helix α5 at the dimer interface^23,32^. The striking correspondence between these conformational changes in PdeL and those observed in BifA suggests that distinct regulatory inputs may converge on a common molecular mechanism of phosphodiesterase activation. Whether metal recruitment by the anchoring glutamate is a general feature of EAL phosphodiesterases remains to be established.

The functional implications of the asymmetric BifA dimer remain unresolved. Our data cannot distinguish between a mechanism in which the two active sites operate alternately, with the metal-loaded state switching between chains during successive turnovers, and one that also permits a symmetric state with both subunits loaded with metal. Whereas E551 of protomer A participates in agonist binding at the dimer interface, E551 of protomer B contributes to metal coordination in the active site. This arrangement raises the possibility that the two catalytic centres of the EAL dimer operate in a functionally non-equivalent manner. A precedent for such functional asymmetry exists in the RocR tetramer, in which the substrate-binding pockets of two of the four EAL subunits are occluded *in trans* by neighbouring REC domains^41^. In BifA, however, asymmetry emerges within the isolated EAL dimer, independently of accessory regulatory domains.

The conformational asymmetry observed here may also have implications for the physiological regulation of BifA. We previously proposed that HecE and H6-335-P1 exert their opposing effects on BifA activity by shifting the conformational equilibrium of the enzyme in opposite directions^9^. Our findings raise the possibility that HecE favours a symmetric arrangement of the EAL dimer, retaining both anchoring glutamates at the dimer interface and thereby preventing recruitment of the additional metal ion.

Finally, the differential conservation of the H6-335-P1-binding pocket offers opportunities for the rational design of phosphodiesterase agonists with distinct activity spectra. While the interaction of the diaminopyrazole moiety with highly conserved structural elements may account for the ability of H6-335-P1 to stimulate phylogenetically distant phosphodiesterases, sequence variation at the α6–α6 interface may contribute to its selectivity. Whether this selectivity arises from differences in ligand affinity or in the ability of individual enzymes to undergo the conformational rearrangements required for activation remains to be established. Retaining the diaminopyrazole scaffold while modifying the aryl substituent could therefore enable the development of agonists tailored to individual phosphodiesterases or with broader activity across bacterial species. Our findings thus provide a structural framework for the development of small-molecule agonists as biofilm-dispersing agents.

## Materials and Methods

### Constructs

All constructs carried a vector-encoded N-terminal His tag. Full-length BifA was cloned into pRSFDuet by Gibson assembly. The isolated EAL domain of BifA (BifA_EAL_, residues 426–662) was expressed from pRSFDuet and had a calculated monomer mass of 30.3 kDa.

To promote dimerisation, a 30-residue parallel coiled coil derived from the *Saccharomyces cerevisiae* transcription factor GCN4 was fused to the N-terminus of BifA_EAL_ via an (SGG)_3_ linker. The resulting construct (CC-BifA_EAL_) had a calculated monomer mass of 37 kDa.

The same GCN4 coiled coil was fused to the EAL domains of 15 additional phosphodiesterases selected from phylogenetically diverse bacteria. All retained the catalytic residues and the DDFG motif of loop 6. Supplementary Table 3 lists the EAL-domain lengths and solubility of all 16 coiled-coil constructs.

### Protein expression and purification

*E. coli* BL21-Lemo (DE3) was used for expression. Precultures were inoculated from single colonies and grown overnight at 37 °C in LB containing 50 µg/mL kanamycin with shaking. These precultures were used to inoculate 1 L LB cultures containing the same antibiotic. At an OD_600_ of 0.6–0.8, expression was induced with 500 µM IPTG for 16 h at 17 °C. Cells were harvested and stored at −80 °C.

Cells were resuspended in 20 mM Tris, 200 mM NaCl, 5 mM MgCl_2_, 10 mM imidazole and 1 mM TCEP (pH 8.0), supplemented with PMSF, lysozyme and DNase. Cells were lysed with a fluidiser. Lysates were cleared at 13,000 rpm for 50 min at 4 °C. Protein was purified by immobilised metal affinity chromatography on an ÄKTA system. The elution buffer contained 20 mM Tris, 200 mM NaCl, 5 mM MgCl_2_, 500 mM imidazole and 1 mM TCEP. Fractions eluting at approximately 80% elution buffer were further purified by size-exclusion chromatography on a HiLoad 16/600 Superdex 200 pg column in 20 mM Tris, 200 mM NaCl, 5 mM MgCl_2_. Fractions were concentrated with Amicon Ultra filters and stored at −80 °C.

BifA_EAL_ was obtained at 6–9 mg/mL and CC-BifA_EAL_ at 5–10 mg/mL. For the comparative activity assays, the coiled-coil constructs were purified on nickel beads and desalted on PD-10 columns without a separate size-exclusion chromatography step. The His tag was not removed.

### Size-exclusion chromatography coupled to multi-angle light scattering (SEC–MALS)

Samples (100 µL) were separated on a Superdex 200 column at 0.5 mL/min in 20 mM Tris, 200 mM NaCl and 5 mM MgCl_2_ (pH 8.0). The column was coupled to a HELEOS 8+ multi-angle light scattering detector and an Optilab rEX refractive index detector (Wyatt). Molar masses were calculated in Astra 6 (Wyatt). Band broadening, inter-detector delay and detector normalisation were corrected with bovine serum albumin in the same buffer. BifA_EAL_ was run at 1, 5 and 9 mg/mL, corresponding to 33, 165 and 297 µM. Ligand-containing samples were run at 5 mg/mL protein with 1 mM H6-335-P1, 1 mM c-di-GMP or both, and 10 mM CaCl_2_. For these runs, MgCl_2_ was replaced by CaCl_2_ to prevent c-di-GMP hydrolysis. CC-BifA_EAL_ was run at 100 µM. Mass fractions were calculated from the molar mass distribution across the elution peak.

### Analytical ultracentrifugation

Sedimentation velocity experiments were performed on a Beckman XL-I with an An-50 Ti rotor at 42,000 rpm and 20 °C, using 400 µL samples in 12 mm double-sector charcoal-filled Epon centrepieces. BifA_EAL_ was used at 0.5, 1.0 and 2.0 mg/mL, corresponding to 16.5, 33 and 66 µM, in 20 mM Tris, 50 mM NaCl, 5 mM MgCl_2_, pH 8.0, with either 5% DMSO or 100 µM H6-335-P1. A total of 176 radial scans were recorded overnight with interference optics and with absorbance optics at 450 nm to follow the sedimentation of H6-335-P1. Each condition was measured once. Integrated peak areas are given in Supplementary Table 1.

### Isothermal titration calorimetry

Measurements were made on an automated PEAQ-ITC instrument (Malvern Panalytical) at 25 °C, with 19 injections of 2 µL at 180 s intervals, a stirring speed of 750 rpm and high feedback gain. The sample cell contained 50 µM CC-BifA_EAL_ from the dimeric fraction in 20 mM Tris, 200 mM NaCl, 10 mM MgCl_2_, 2 mM TCEP, pH 8.0, with 5% DMSO. H6-335-P1 (1 mM in the same buffer) was injected into the cell. The control titration used buffer containing 5% DMSO. Data were integrated and fitted with a one-set-of-sites model in MicroCal PEAQ-ITC Analysis Software v1.41, with the stoichiometry fixed at 0.5 ligand molecules per protomer (one per dimer) because the *c* value was too low for *N* to be determined from the isotherm.

### Phosphodiesterase activity assays

Phosphodiesterase (PDE) activity was monitored using the c-di-GMP biosensor cdGreen2. Assays were performed at 30 °C in clear, flat-bottom 96-well tissue culture plates (Falcon) using a Synergy H1 plate reader (BioTek). The assay buffer contained 20 mM Tris–HCl (pH 8.0), 200 mM NaCl and 5 mM MgCl_2_. The sensor (300 nM cdGreen2) was equilibrated with 25 µM c-di-GMP for at least 1 h at 30 °C before reactions were initiated by addition of the enzyme mixture. After a dead time of approximately 1 min, fluorescence was recorded from the bottom of the plate at 530 nm with excitation at 497 and 405 nm (gain 90 for both). Each plate included control wells containing the sensor alone or the sensor with c-di-GMP. All assays were performed in triplicate.

For dose–response measurements with the BifA GGDEF–EAL construct (BifA_GGDEF–EAL_, Fig. 5c–e), twofold dilution series of GTP (from 100 mM) and of H6-335-P1 (from 10 mM in DMSO) were prepared. Aliquots of BifA_GGDEF–EAL_ (20 µL, 54 µM) were mixed with 5 µL of each dilution or double-distilled water and pre-incubated for 1.5 h at room temperature. Reactions were started by adding 5 µL of each mixture to 95 µL of the pre-equilibrated sensor–substrate mixture, giving a final protein concentration of 2.16 µM BifA_GGDEF–EAL_ and final ligand concentrations of 0– 1,000 µM GTP or 0–100 µM H6-335-P1. A control reaction contained 50 mM CaCl_2_ in addition to 2.16 µM BifA_GGDEF–EAL_ and 100 µM H6-335-P1. Signals were recorded every 90 s for 18 h.

To compare responses to H6-335-P1, the nine soluble coiled-coil constructs (CC-EAL1/BifA, CC-EAL2/PdeL, CC-EAL3/PdeA, CC-EAL4/O395, CC-EAL6/RocR, CC-EAL7/RmcA, CC-EAL8/DosP, CC-EAL10/RmdB and CC-EAL11/DipA) were tested at a single ligand concentration (Fig. 5b). For each enzyme, 40 µL of CC-EAL stock solution (25 µM) were mixed with 4.5 µL of either 10 mM H6-335-P1 in DMSO or DMSO alone, distributed as 10 µL aliquots into round-bottom wells and pre-incubated for 30 min at room temperature. Reactions were started by transferring 8 µL of each mix into 90 µL of the pre-equilibrated sensor–substrate mixture, giving a final protein concentration of 1.83 µM for each PDE and a final H6-335-P1 concentration of approximately 82 µM.

Progress curves were analysed as described previously^18^. Individual replicates were fitted in GraphPad Prism 9 using the *“[Inhibitor] vs. response – Variable slope (four parameters)”* equation, with the top and bottom parameters shared across data sets within each experiment. Specific PDE activity was calculated as ([cdG] − *K*_d_(cdGreen2)) / (*t*_½_ × [PDE]), where [cdG] is the initial c-di-GMP concentration (µM), *K*_d_(cdGreen2) is the dissociation constant of cdGreen2 for c-di-GMP (1.24 µM), *t*_½_ is the time at which the cdGreen2 signal is half-maximal (s) and [PDE] is the enzyme concentration (µM).

Fold stimulation was calculated for each enzyme by dividing its specific activity in the presence of H6-335-P1 by that of the matched DMSO control. Differences in specific activity were assessed by two-way ANOVA followed by Tukey’s multiple comparisons test in GraphPad Prism 9. In Fig. 5b, **** denotes an adjusted *P* value < 0.0001.

### Crystallisation

BifA_EAL_ was purified in 20 mM Tris, 200 mM NaCl, 5 mM MgCl_2_, 2 mM TCEP and concentrated to 6 mg/mL. For co-crystallisation, 500 µL of protein at 6 mg/mL was mixed with 11 µL of H6-335-P1 at 100 mM in DMSO and 55 µL of PEG 1500, giving final concentrations of 2 mM ligand and 10% PEG 1500. The mixture was left for 15 min at room temperature and centrifuged to remove aggregates. Sitting drops were set in 3-drop MRC plates with a Gryphon robot (Art Robbins Instruments) by vapour diffusion at 18 °C. Crystals appeared after three weeks in 0.2 M sodium thiocyanate and 20% (w/v) PEG 3350, condition B2 of the JCSG-plus screen, and the condition was then optimised to improve crystal yield. Crystals were flash-cooled directly in liquid nitrogen without additional cryoprotectant.

### Data collection, structure solution and refinement

Diffraction data were collected at 100 K at the Swiss Light Source (SLS). The wavelength was 1.00004 Å for the asymmetric complex and 0.97625 Å for the symmetric complex and the complex with the disordered β4–α4 loop. Data were indexed and integrated with XDS (build 20230630), converted to MTZ format with gemmi-xds2mtz 0.6.4-dev and scaled and merged with AIMLESS 0.7.15, and a free set comprising 5% of reflections was assigned with FREERFLAG. The high-resolution limit was set by a CC_½_ of at least 0.3, with no cut-off applied on I/σ(I).

The complex with the asymmetric dimer diffracted to 1.48 Å in space group P2_1_, with unit-cell dimensions a = 53.3 Å, b = 65.6 Å, c = 80.9 Å and β = 107.8°. The complex with the disordered β4–α4 loop in chain A diffracted to 2.27 Å in the same space group, with unit-cell dimensions a = 54.4 Å, b = 65.2 Å, c = 80.7 Å and β = 107.9°, and was isomorphous with the asymmetric form. The complex with the symmetric dimer diffracted to 1.68 Å in space group P6, with unit-cell dimensions a = b = 139.9 Å, c = 61.5 Å and γ = 120°. Full data-collection statistics are given in Supplementary Table 2.

All three structures were solved by molecular replacement in Phaser as implemented in Phenix 1.14-3260, using apo BifA_EAL_ (PDB 8ARV)^9^ as the search model. Merged intensities were converted to amplitudes by the French–Wilson method within phenix.refine, and the models were refined in three macrocycles combining rigid-body refinement of the two protomers with refinement of individual coordinates in reciprocal and real space and of individual isotropic B-factors, using riding hydrogens, automatic correction of Asn, Gln and His side-chain flips, automatic water picking and optimisation of the X-ray to stereochemistry weight. Refinement alternated with manual rebuilding in Coot 0.9 and 1.0. Models were validated with MolProbity as implemented in Phenix 1.14-3260. Refinement and validation statistics are given in Supplementary Table 2.

### Analysis of the anchoring glutamate in the EAL family

EAL-domain structures were identified by sequence rather than by existing annotation. Chain sequences from the wwPDB pdb_seqres release file were filtered to protein chains of at least 50 residues and searched against the Pfam EAL profile hidden Markov model PF00563 using HMMER as implemented in pyhmmer at an E-value threshold of 0.01, and matching entries were downloaded as mmCIF. For each chain the EAL envelope was defined by the PF00563 match and superposed onto the EAL domain of apo BifA (PDB 8ARV, chain A) using the Kabsch algorithm on the Cα atoms of shared HMM match columns, with iterative trimming to a robust core. Residue correspondence was taken from the shared match columns, so that equivalent positions were identified independently of conformation. Chains were excluded from superposition if the number of shared match columns fell below the default threshold in the analysis script. Numbering gaps between consecutive modelled residues were padded with placeholder positions so that disorder could not cause the alignment to slip.

For each chain, we measured the displacement of the anchoring glutamate Cα from its position in the reference and the shortest carboxylate-to-carboxylate distance to the residue equivalent to D579. The analysis comprised 78 PDB entries and the three structures reported here, 150 chains in total. A chain was plotted when the anchoring position was ordered and occupied by glutamate and the position equivalent to D579 was an ordered aspartate, which applied to 106 chains (Fig. 4d). The analysis scripts were written in Python with the assistance of Claude (Anthropic).

### Structure prediction

A model of the full-length BifA dimer was generated with AlphaFold 3^25^ using the AlphaFold Server from two copies of the 687-residue sequence. The top-ranked model gave an ipTM of 0.37 and a pTM of 0.43. The buried surface area of 5,200 Å^2^ per protomer was calculated with the PDBePISA server.

## Data availability

Supplementary Tables 1–3 provide the sedimentation peak areas, crystallographic data collection and refinement statistics, and details of the coiled-coil constructs, respectively.

## Acknowledgments

We thank Timothy Sharpe and Tobias Mühlethaler from the Biophysics Facility at Biozentrum, University of Basel, for their assistance with the ITC, SEC–MALS and analytical ultracentrifugation experiments, and Fabienne Hamburger for cloning. We also thank Tilman Schirmer for discussions. We thank the Swiss Light Source, Paul Scherrer Institut, Villigen, Switzerland, and Diamond Light Source, Didcot, UK, for access to the synchrotron and the beamline staff for support during data collection. This study was supported by the Swiss National Science Foundation project grants 310030_208107 and 310030_189253 to U.J. and by a Novo Nordisk Catalyst grant (0104424).

## Supplementary material

**Supplementary Figure 1.**
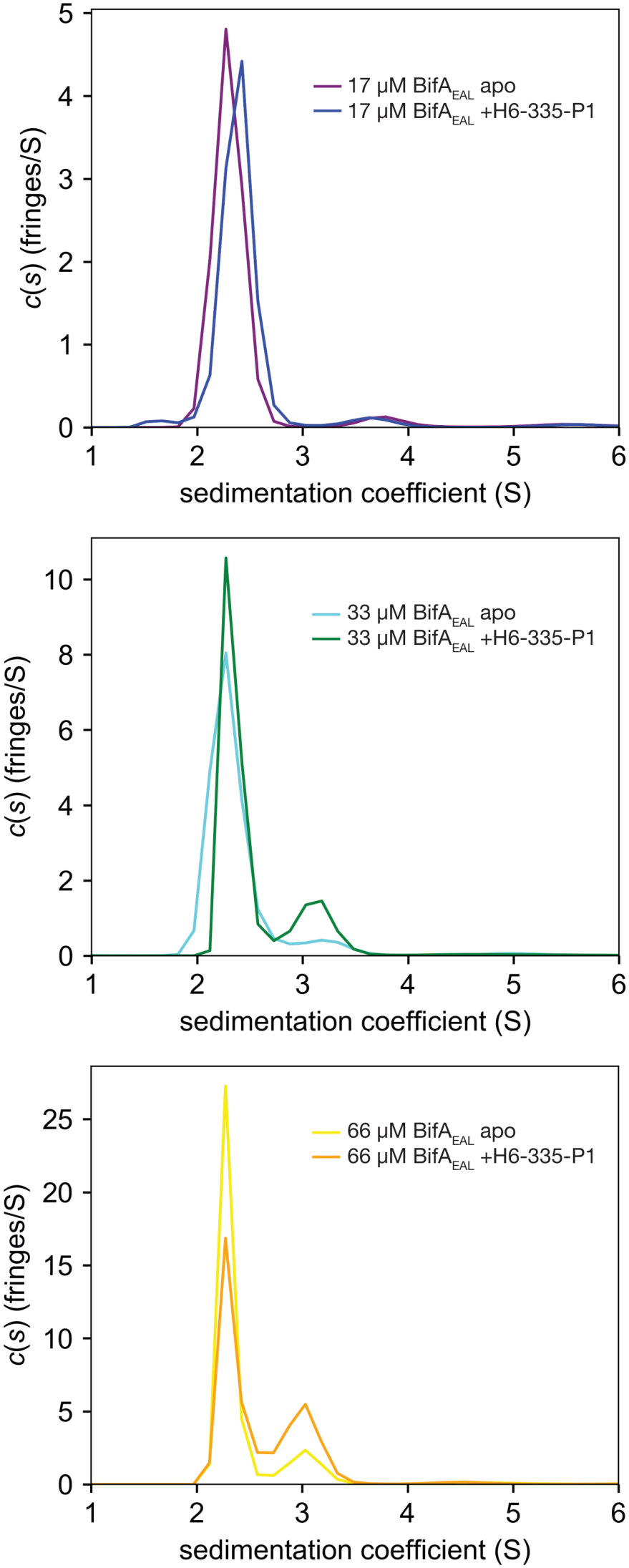
Sedimentation velocity analysis of the BifA EAL domain with and without H6-335-P1. Continuous c(s) distributions of BifA_EAL_ at 16.5 µM (labelled 17 µM, top), 33 µM (middle) and 66 µM (bottom), measured with 5% DMSO (apo) or 100 µM H6-335-P1. The main species sediments at about 2.3 S and a second species at about 3.1 S. The fraction of the 3.1 S species rises with protein concentration, from 2.2% to 10.1% to 15.5% without ligand, and is higher with H6-335-P1, at 6.1%, 22.0% and 37.1%, respectively. Each condition was measured once.

**Supplementary Figure 2.**
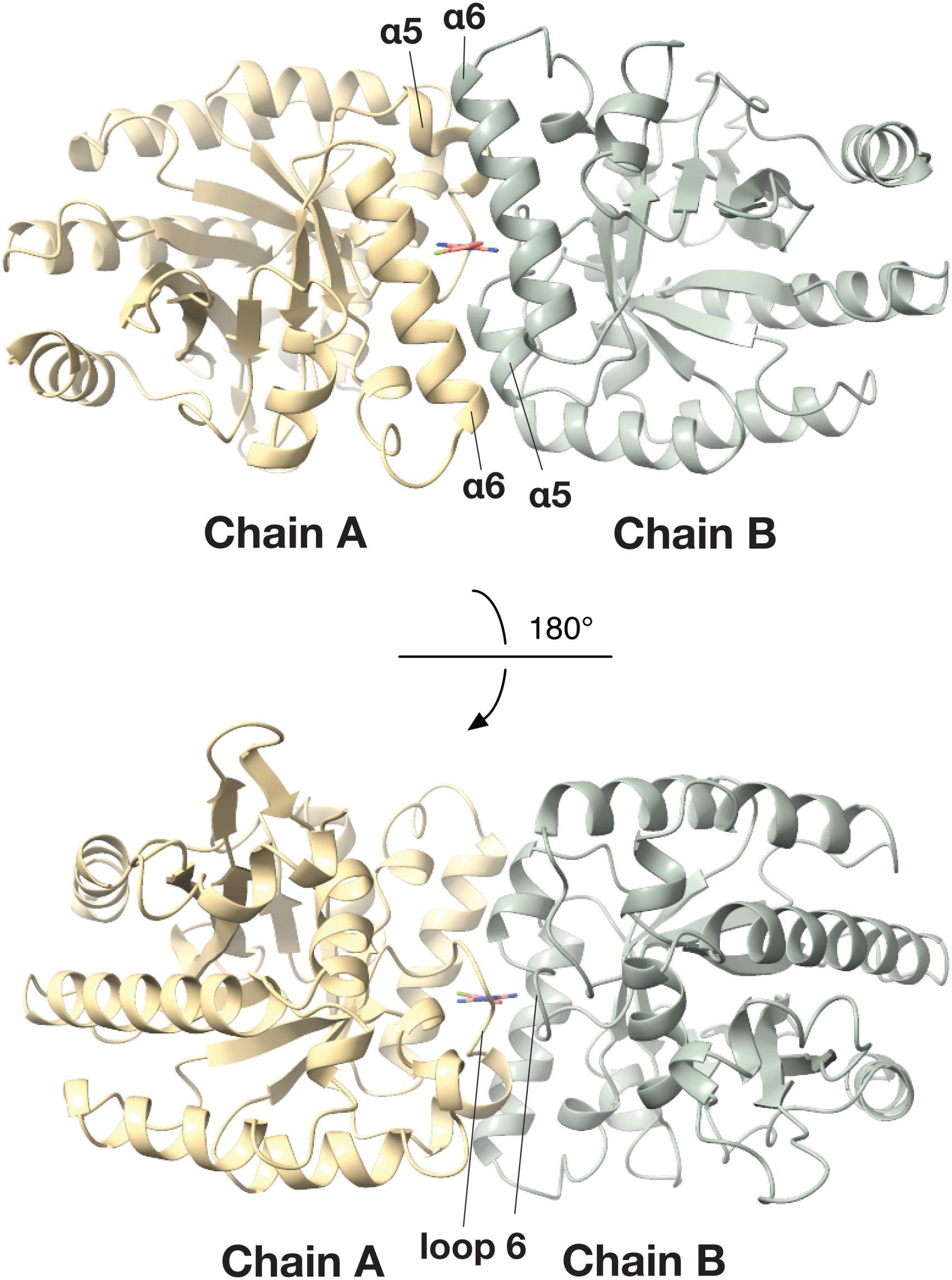
Structural elements forming the BifA EAL dimer interface. Cartoon representation of the BifA EAL domain dimer in complex with H6-335-P1, with chain A in wheat and chain B in pale green and the compound shown as sticks at the interface. In the upper panel, helices α5 and α6 are labelled in both chains. The lower panel is related to the upper one by a rotation of 180° about the horizontal axis and shows loop 6 of both chains. Helices α5 and α6 together with loop 6 constitute the dimerisation interface referred to in the main text and shown in Fig. 2a.

**Supplementary Figure 3.**
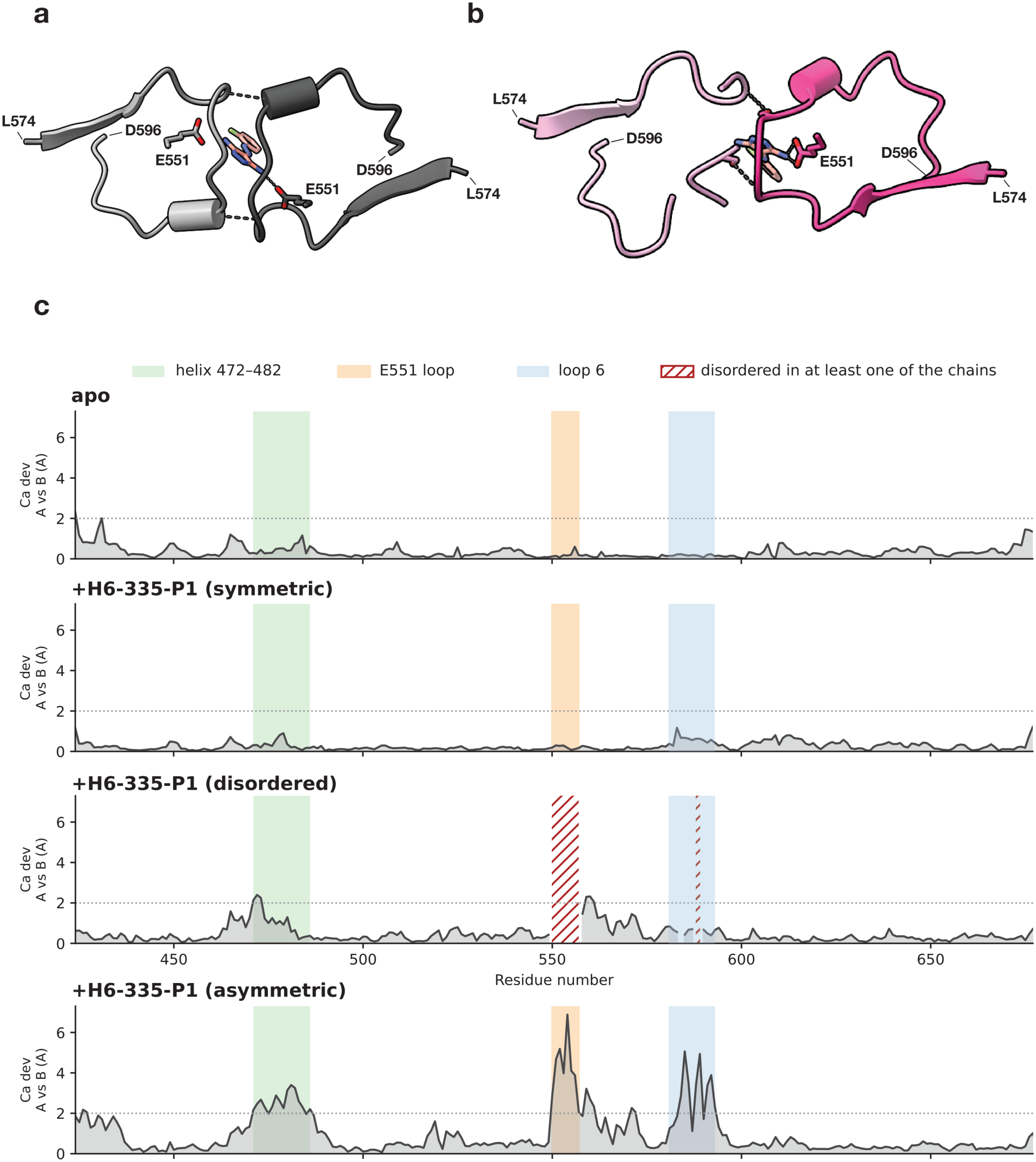
Loop 6 and intradimer asymmetry in the H6-335-P1-bound structures. **a)** Loop 6 region of the symmetric structure (grey) with H6-335-P1 and E551 shown as sticks. **b)** Loop 6 region of the loop-disordered structure (magenta), in which the β4–α4 loop of chain A is disordered. Dashed lines indicate hydrogen bonds. **c)** Per-residue Cα deviation between chains A and B after superposition of the two chains, for the apo, symmetric, asymmetric and disordered structures. Shaded bands mark helix 472–482 (green), the E551 loop (orange) and loop 6 (blue). Hatched red bars mark residues disordered in at least one of the chains. The dotted line marks 2 Å. The asymmetric structure deviates most in the E551 loop, loop 6 and helix 472–482.

**Supplementary Table 1.**
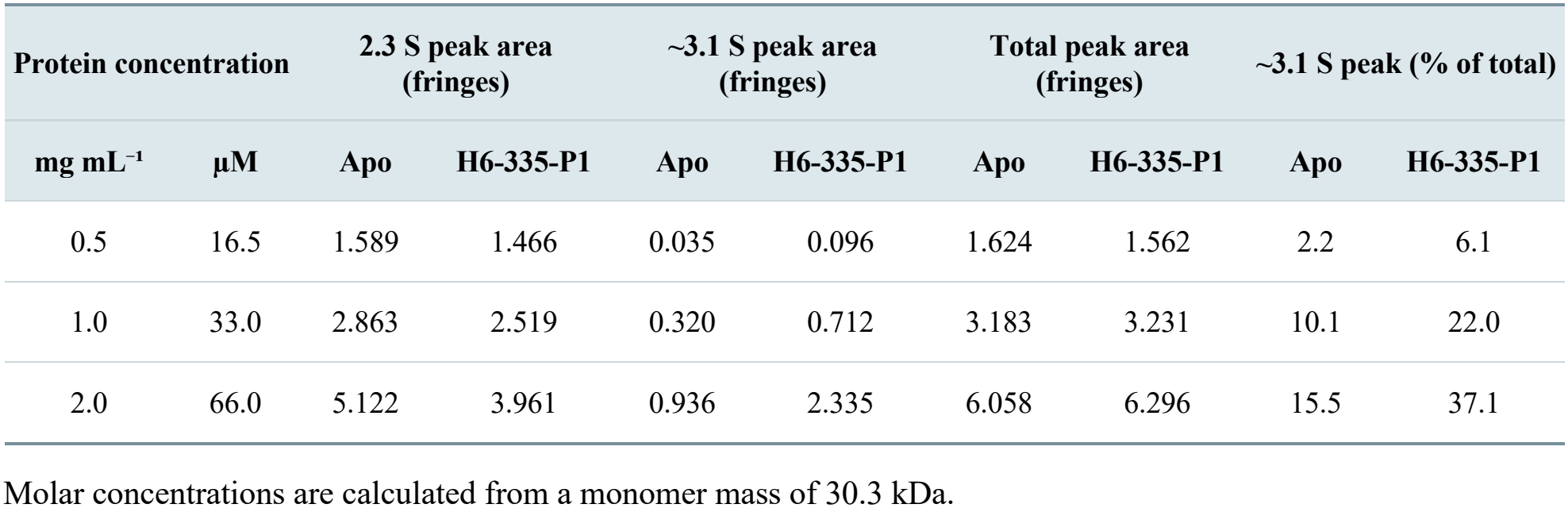
Sedimentation velocity analysis of the BifA EAL domain in the absence and presence of H6-335-P1. Peak areas were obtained by integration of the sedimentation coefficient distributions in Supplementary Figure 1 for BifA_EAL_ in the absence (Apo) and presence (H6-335-P1) of the agonist at three protein concentrations.

**Supplementary Table 2.**
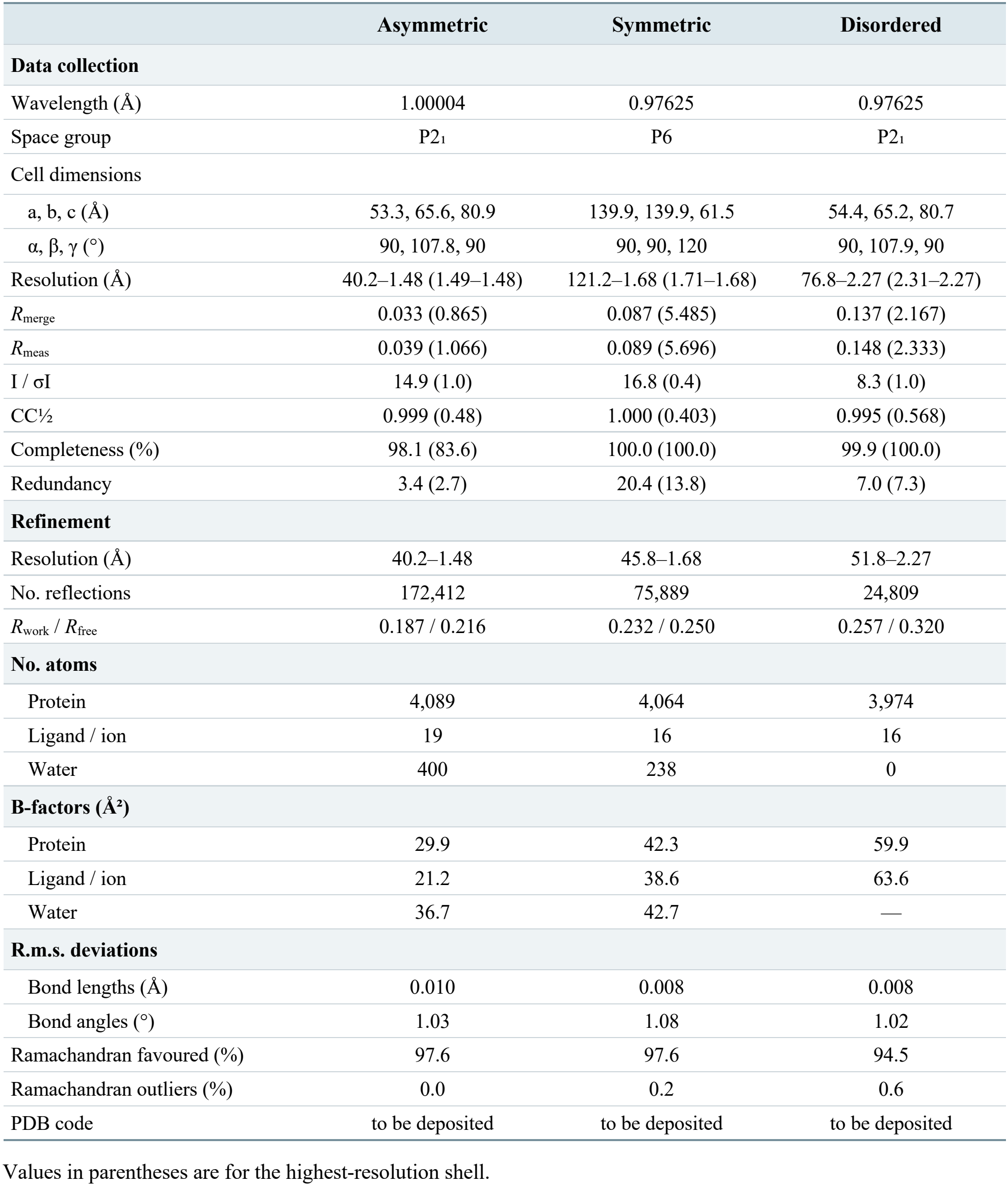
Data collection and refinement statistics.

**Supplementary Table 3.**
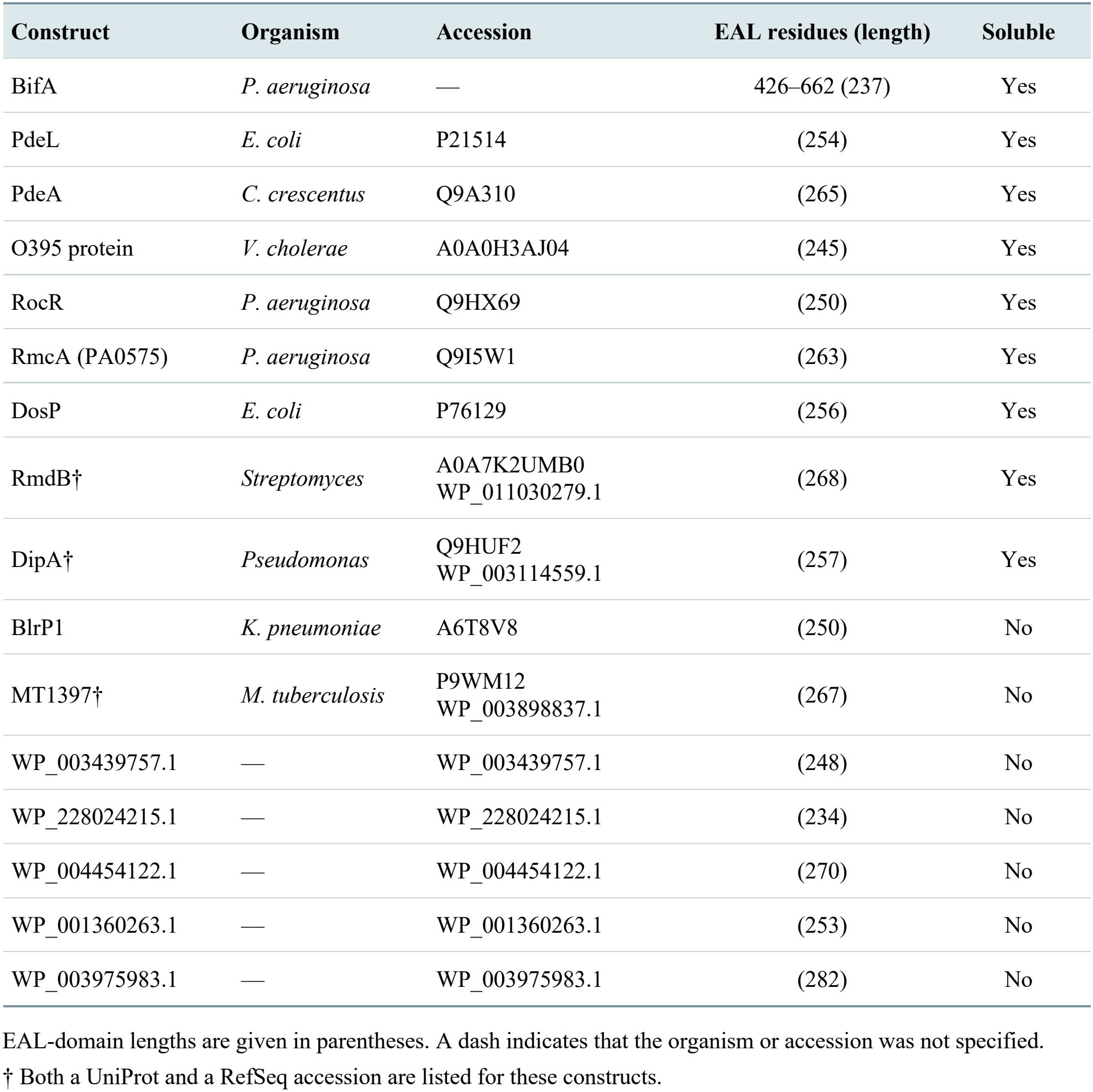
Coiled-coil EAL-domain constructs.

