## Supplementary Figures and Tables for "An anti-biofilm agonist activates the phosphodiesterase BifA by stabilising an asymmetric conformation"

* Correspondence r.diasteixeira@bham.ac.uk, urs.jenal@unibas.ch


#### This file contains the Supplementary Material

### Supplementary material

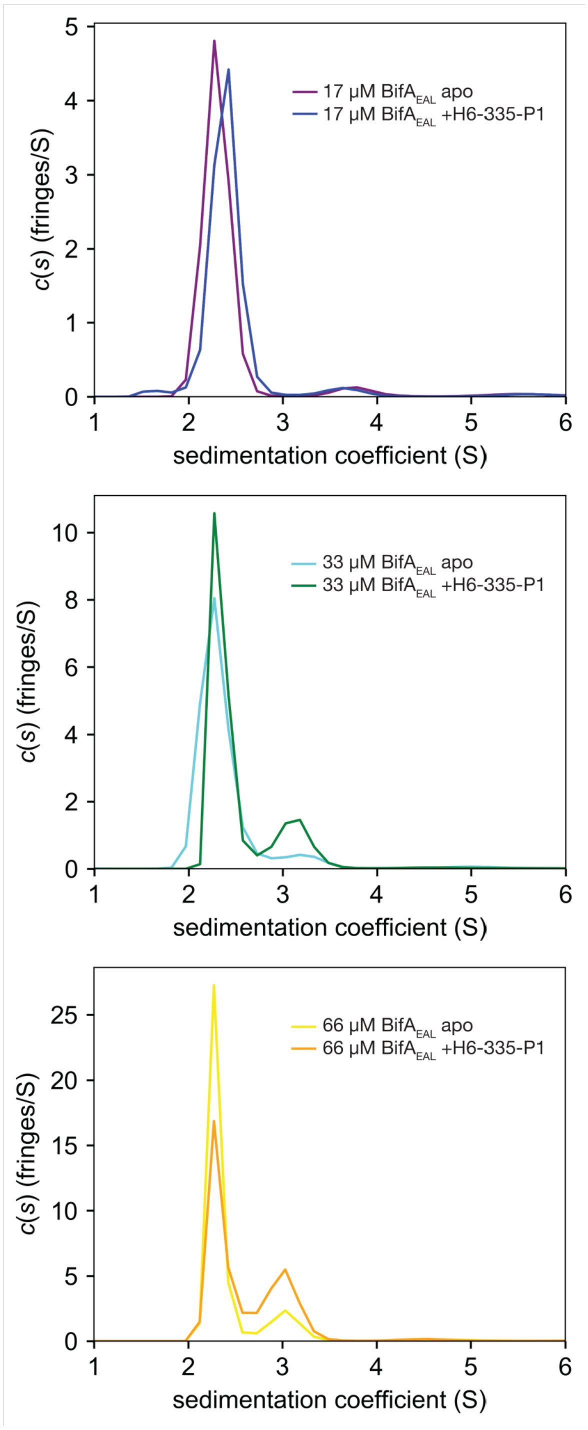


**Supplementary Figure 1. Sedimentation velocity analysis of the BifA EAL domain with and without H6335P1.** Continuous c(s) distributions of $BifA_{EAL}$ at 16.5 µM (labelled 17 µM, top), 33 µM (middle) and 66 µM (bottom), measured with 5% DMSO (apo) or 100 µM H6-335-P1. The main species sediments at about 2.3 S and a second species at about 3.1 S. The fraction of the 3.1 S species rises with protein concentration, from 2.2% to 10.1% to 15.5% without ligand, and is higher with H6-335-P1, at 6.1%, 22.0% and 37.1%, respectively. Each condition was measured once.

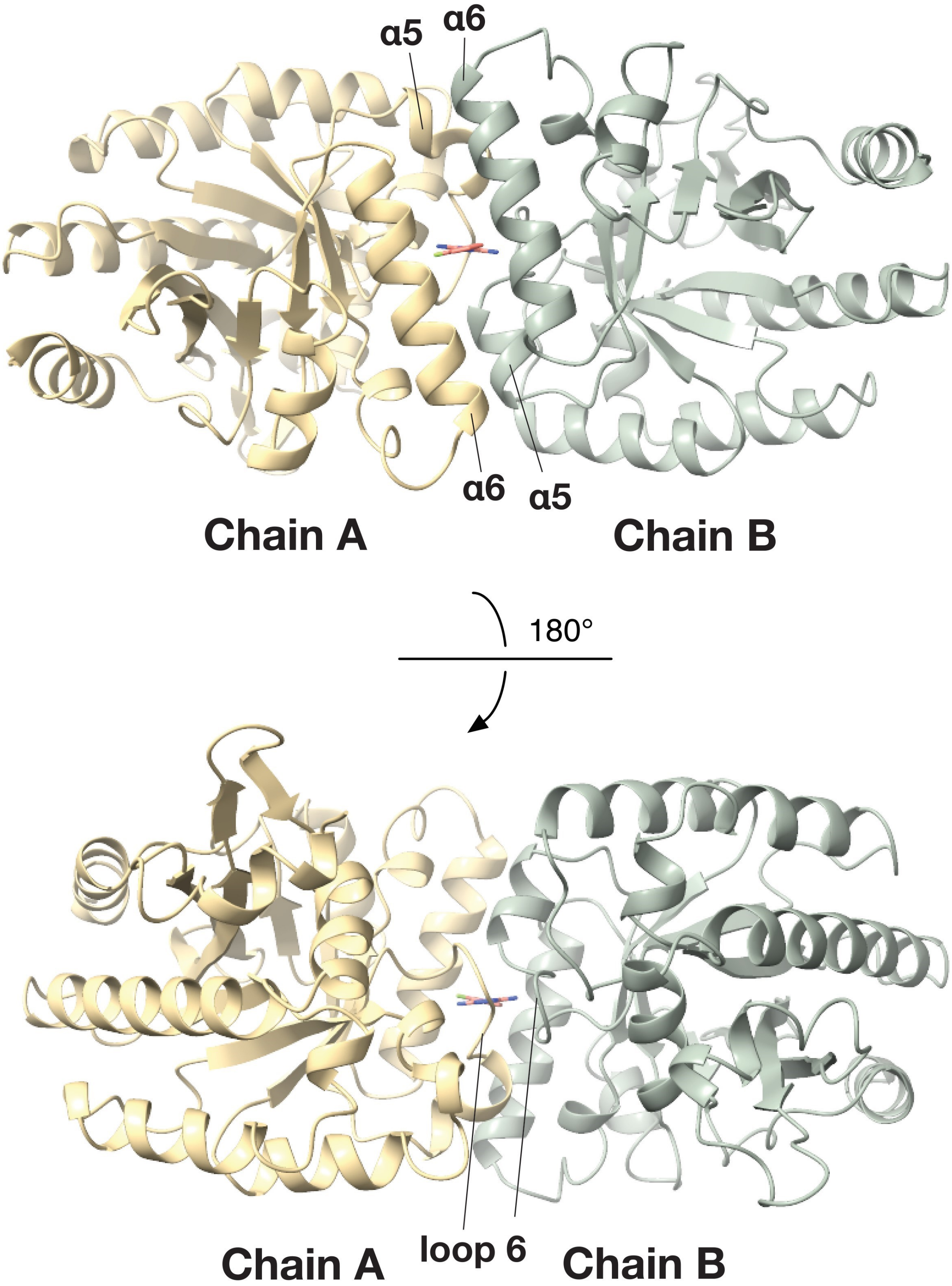


**Supplementary Figure 2. Structural elements forming the BifA EAL dimer interface.** Cartoon representation of the BifA EAL domain dimer in complex with H6-335-P1, with chain A in wheat and chain B in pale green and the compound shown as sticks at the interface. In the upper panel, helices α5 and α6 are labelled in both chains. The lower panel is related to the upper one by a rotation of 180° about the horizontal axis and shows loop 6 of both chains. Helices α5 and α6 together with loop 6 constitute the dimerisation interface referred to in the main text and shown in Fig. 2a.

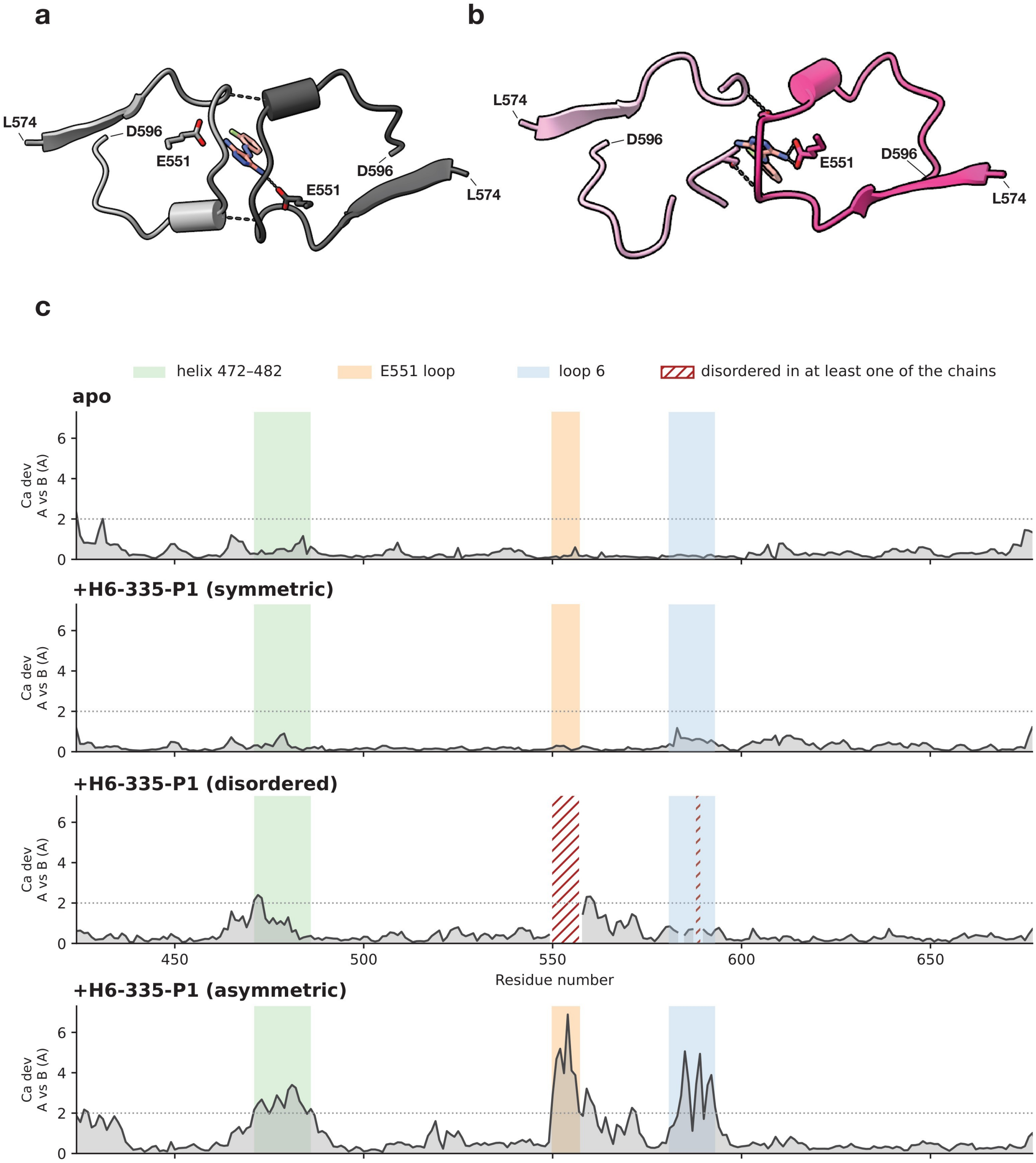


**Supplementary Figure 3. Loop 6 and intradimer asymmetry in the H6-335-P1-bound structures. a)** Loop 6 region of the symmetric structure (grey) with H6-335-P1 and E551 shown as sticks. **b)** Loop 6 region of the loopdisordered structure (magenta), in which the β4–α4 loop of chain A is disordered. Dashed lines indicate hydrogen bonds. **c)** Per-residue Cα deviation between chains A and B after superposition of the two chains, for the apo, symmetric, asymmetric and disordered structures. Shaded bands mark helix 472–482 (green), the E551 loop (orange) and loop 6 (blue). Hatched red bars mark residues disordered in at least one of the chains. The dotted line marks 2 Å. The asymmetric structure deviates most in the E551 loop, loop 6 and helix 472–482.

#### Supplementary Table 1. Sedimentation velocity analysis of the BifA EAL domain in the absence and presence of H6-335-P1.

Peak areas were obtained by integration of the sedimentation coefficient distributions in Supplementary Figure 1 for $BifA_{EAL}$ in the absence (Apo) and presence (H6-335-P1) of the agonist at three protein concentrations.

| **Protein concentration** | | **2.3 S peak area (fringes)** | | **~3.1 S peak area (fringes)** | | **Total peak area total) (fringes)** | | **~3.1 S peak (% of** | |
|---|---|---|---|---|---|---|---|---|---|
| **mg $mL^{-1}$** | **μM** | **Apo** | **H6-335-P1** | **Apo** | **H6-335-P1** | **Apo** | **H6-335-P1** | **Apo** | **H6-335-P1** |
| 0.5 | 16.5 | 1.589 | 1.466 | 0.035 | 0.096 | 1.624 | 1.562 | 2.2 | 6.1 |
| 1.0 | 33.0 | 2.863 | 2.519 | 0.320 | 0.712 | 3.183 | 3.231 | 10.1 | 22.0 |
| 2.0 | 66.0 | 5.122 | 3.961 | 0.936 | 2.335 | 6.058 | 6.296 | 15.5 | 37.1 |

Molar concentrations are calculated from a monomer mass of 30.3 kDa.

### Supplementary Table 2. Data collection and refinement statistics.

| | Asymmetric | Symmetric | Disordered |
|---|---|---|---|
| **Data collection** | | | |
| Wavelength (Å) | 1.00004 | 0.97625 | 0.97625 |
| Space group | $P2_1$ | P6 | $P2_1$ |
| Cell dimensions | | | |
| a, b, c (Å) | 53.3, 65.6, 80.9 | 139.9, 139.9, 61.5 | 54.4, 65.2, 80.7 |
| α, β, γ (°) | 90, 107.8, 90 | 90, 90, 120 | 90, 107.9, 90 |
| Resolution (Å) | 40.2–1.48 (1.49–1.48) | 121.2–1.68 (1.71–1.68) | 76.8–2.27 (2.31–2.27) |
| $R_{merge}$ | 0.033 (0.865) | 0.087 (5.485) | 0.137 (2.167) |
| $R_{meas}$ | 0.039 (1.066) | 0.089 (5.696) | 0.148 (2.333) |
| I / σI | 14.9 (1.0) | 16.8 (0.4) | 8.3 (1.0) |
| CC½ | 0.999 (0.48) | 1.000 (0.403) | 0.995 (0.568) |
| Completeness (%) | 98.1 (83.6) | 100.0 (100.0) | 99.9 (100.0) |
| Redundancy | 3.4 (2.7) | 20.4 (13.8) | 7.0 (7.3) |
| **Refinement** | | | |
| Resolution (Å) | 40.2–1.48 | 45.8–1.68 | 51.8–2.27 |
| No. reflections | 172,412 | 75,889 | 24,809 |
| $R_{work}$ / $R_{free}$ | 0.187 / 0.216 | 0.232 / 0.250 | 0.257 / 0.320 |
| **No. atoms** | | | |
| Protein | 4,089 | 4,064 | 3,974 |
| Ligand / ion | 19 | 16 | 16 |
| Water | 400 | 238 | 0 |
| **B-factors ($Å^2$)** | | | |
| Protein | 29.9 | 42.3 | 59.9 |
| Ligand / ion | 21.2 | 38.6 | 63.6 |
| Water | 36.7 | 42.7 | — |
| **R.m.s. deviations** | | | |
| Bond lengths (Å) | 0.010 | 0.008 | 0.008 |
| Bond angles (°) | 1.03 | 1.08 | 1.02 |
| Ramachandran favoured (%) | 97.6 | 97.6 | 94.5 |
| Ramachandran outliers (%) | 0.0 | 0.2 | 0.6 |
| PDB code<br>to be deposited | to be deposited | | to be deposited |

Values in parentheses are for the highest -resolution shell.

#### Supplementary Table 3. Coiled-coil EAL-domain constructs.

| Construct | Organism | Accession | EAL residues (length) | Soluble |
| --- | --- | --- | --- | --- |
| BifA | *P. aeruginosa* | — | 426–662 (237) | Yes |
| PdeL | *E. coli* | P21514 | (254) | Yes |
| PdeA | *C. crescentus* | Q9A310 | (265) | Yes |
| O395 protein | *V. cholerae* | A0A0H3AJ04 | (245) | Yes |
| RocR | *P. aeruginosa* | Q9HX69 | (250) | Yes |
| RmcA (PA0575) | *P. aeruginosa* | Q9I5W1 | (263) | Yes |
| DosP | *E. coli* | P76129 | (256) | Yes |
| RmdB† | *Streptomyces* | A0A7K2UMB0<br>WP_011030279.1 | (268) | Yes |
| DipA† | *Pseudomonas* | Q9HUF2<br>WP_003114559.1 | (257) | Yes |
| BlrP1 | *K. pneumoniae* | A6T8V8 | (250) | No |
| MT1397† | *M. tuberculosis* | P9WM12<br>WP_003898837.1 | (267) | No |
| WP_003439757.1 | — | WP_003439757.1 | (248) | No |
| WP_228024215.1 | — | WP_228024215.1 | (234) | No |
| WP_004454122.1 | — | WP_004454122.1 | (270) | No |
| WP_001360263.1 | — | WP_001360263.1 | (253) | No |
| WP_003975983.1 | — | WP_003975983.1 | (282) | No |

EAL-domain lengths are given in parentheses. A dash indicates that the organism or accession was not specified.

† Both a UniProt and a RefSeq accession are listed for these constructs.
